# A three-way logic gate on the ribosome processes light, temperature and clock signals

**DOI:** 10.64898/2026.12.12.773524

**Authors:** Mairaj Bibi, Suchana Chakravarty, Tian Hong, Albrecht G. von Arnim

**Author notes:** The author responsible for distribution of materials integral to the findings presented in this article in accordance with the policy described in the Author guidelines (https://academic.oup.com/plphys/pages/author-guidelines) is Albrecht G. von Arnim.

## Abstract

Besides the diel alternation of light and darkness, a cycle of warm and cool temperature is a global feature of terrestrial life. The circadian clock is entrained by temperature shifts; the clock also gates certain physiological responses to temperature. Otherwise, little is known about how responses to light and temperature are integrated with the circadian clock during cellular signaling. Phosphorylation of the ribosomal protein eS6 (eS6-P) in *Arabidopsis thaliana* seedlings served as a model system to investigate how diel temperature cycles are integrated with light and clock signals. Light stimulates, but warm temperature represses eS6-P. Thus, in a typical environment, light and temperature influence eS6-P in an incoherent manner. We followed the dynamics of eS6-P under five different temperature regimes, in clock-enabled and clock-deficient plants, and under long day and continuous light. Under constant temperature, eS6-P peaked during the day, but under certain temperature cycles eS6-P peaked during the night. Mathematical modeling constrained by experimental data inferred a parsimonious regulatory network where light, temperature, and the clock regulate kinase and phosphatase activities targeting eS6. This model suggested essential interactions of the three signals with both additive and multiplicative integration modes at the phosphatase level. Taken together, the circadian clock bolsters the response to temperature, not light, in this signaling system. Under the most natural temperature regime for Arabidopsis (16ºC day and 4ºC night) eS6-P did not cycle perceptibly. This suggests that eS6-P may serve as a homeostatic sensor that integrates multiple, dynamic environmental inputs.

## Introduction

Plants grow and develop in a physical environment characterized by a diel cycle of light and darkness, which is commonly accompanied by a diel cycle of ambient temperature. The circadian clock affords the plant a way to track the time of day independent of environmental conditions. The clock thus anticipates future changes in the environmental conditions and contextualizes current environmental conditions in light of the time of day.

The notion that the clock anticipates dawn and dusk is well established. That the clock also anticipates changes in temperature is less well established, but will be one focal point of this study. Temperature and the clock interact primarily in three ways (Anton-Sales et al. 2026)). First, the circadian clock can be entrained by temperature shifts acting as a ‘zeitgeber’ (time giver), instead of the daily light-on stimulus (Salome and McClung 2005; Thines and Harmon 2010; Wang et al. 2022). The properties of the clock differ depending on whether it was entrained by temperature or light (Greenham et al. 2020; Michael et al. 2003). Second, via the clock, time-of-day can influence the amplitude of genetically encoded responses to changes in ambient temperature, a phenomenon generally known as gating (Blair et al. 2022; Bonnot et al. 2021; Grinevich et al. 2019). Third, the central oscillator of the circadian clock runs with similar amplitude and phase regardless of the ambient temperature - it is substantially temperature-compensated (Edwards et al. 2005; Gould et al. 2006; Maeda and Nakamichi 2025; Salome et al. 2010).

This study investigates how *Arabidopsis thaliana* integrates two fundamental diel rhythms, warm versus cold temperature, and daylight versus darkness, with the help of the circadian clock. Understanding this may help to predict how plants in a given locality respond to global warming; or how one species of plant can thrive across a wide range of latitudes that differ in daylengths and temperature cycles. The circadian clock often functions to anticipate the diel alternation between light and darkness. Less well appreciated is that the clock also anticipates diel changes in ambient temperature (Oravec and Greenham 2022). For this study, we identified a cellular response that is induced by light and by cold temperature. This way, the two influences will typically be at odds or incoherent. How does the plant resolve this dilemma? Moreover, we selected a cellular response in which the circadian clock adjudicates between the incoherent environmental signals by taking the side of (cold) temperature rather than light.

The phosphorylation of the ribosomal protein eS6 (eS6-P) on its extreme C-terminal serine and threonine residues occurs throughout the eukaryotes. This signaling event is highly dynamic and sensitive to the environment (Chen et al. 2018; Enganti et al. 2018; Williams et al. 2003). Its biochemical significance is still being debated actively. Various studies have implicated eS6-P in translational tuning of mRNAs (Bohlen et al. 2021; Chen et al. 2018; Mancera-Martinez et al. 2021), gene expression for ribosome biogenesis and the cell cycle (Dasgupta et al. 2024), or higher-scale growth and development (Meyuhas 2015; Ring et al. 2023; Yerlikaya et al. 2016). More relevant here, eS6-P is well suited as a model system to address the interaction between light, temperature, and the circadian clock. First, previous work established that Arabidopsis eS6-P integrates light-dark signals with clock signals in an incoherent manner (Enganti et al. 2018). Mathematical modeling validated that this unusual circuitry makes the eS6-P signaling system sensitive to the timing of dawn (Panchy et al. 2020), an unconventional feature, given that dawn is generally thought of as an immutable time-giver, rather than an environmental variable. Second, eS6-P is a direct and *bona fide* specific output of the Target of Rapamycin - S6 kinase pathway (TOR-S6K), whereby plants regulate the cell cycle and translation in response to growth promoting stimuli such as light, sugars, and auxin (Artins et al. 2024; Boix et al. 2024; Busche et al. 2021; Dobrenel et al. 2016; Liu et al. 2025; Pfeiffer et al. 2016; Turck et al. 2004).

eS6-P is also induced by cold and reduced by heat (Enganti et al. 2018; Turck et al. 1998; Williams et al. 2003). Will light, temperature, and clock signals be integrated in an additive manner or a more complex, conditional manner? Rather than applying heat- and cold-shock treatments, we exposed plants to diel temperature cycles from the range normally encountered by Arabidopsis in its natural environment (4ºC-28ºC). The temperature-driven cycle of eS6-P was in phase with the previously established clock-driven cycle, suggesting that indeed the clock functions as a proxy for ‘temperature’ in this signaling system. The CCA1 overexpressor strain (CCA1-OE) of Arabidopsis is clock deficient (Wang and Tobin 1998). In free-running conditions in continuous light, its central oscillator mRNAs *TOC1, PRR5, PRR7*, and *PRR9* no longer cycle (Matsushika et al. 2002). In a light-dark cycle, the central oscillator mRNAs are derepressed (*CCA1, PRR5/7/9*, and *GI*) or repressed (*ELF4*) resulting in cycles that are shallower by over 30-fold and some cycles are phase-shifted (*LUX, TOC1*, and *PRR5*) compared to wild type (Missra et al. 2015). By comparing the clock-enabled wild type and partially or fully clock-deficient CCA1-OE strains we uncovered multiple pieces of evidence that the clock supports the (positive) effect of (cold) temperature on eS6-P. By screening multiple plausible regulatory networks with mathematical modeling, we inferred a set of interaction modes of light, temperature and clock signals that reproduced our experimental observations. The model explained why temperature trumps light under many scenarios, and why realistic, mild temperature cycles abolish the cycle of eS6-P. The structures of the best performing models suggested the essentiality of both additive and multiplicative forms of integration of three signals at the phosphatase level. Together, our study provides a quantitative description of nonlinear interactions of multiple environmental and internal signals in the context of a major plant signaling pathway.

## Results

The phosphorylation of ribosomal protein eS6 (eS6-P) is highly dynamic and influenced by multiple environmental and endogenous factors, including light and darkness, sugars, auxin, and the circadian clock. High ambient temperatures rapidly reduce eS6-P, while cold temperature increases it (Enganti et al. 2018; Williams et al. 2003). Thus, under a realistic temperature regime, warm during the day and cool at night, the light-dark-cycle and temperature can be expected to affect eS6-P in an opposing manner. Moreover, under continuous light conditions (cLL), the circadian clock boosts eS6-P during the subjective night and reduces it during the subjective day (Choudhary et al. 2015; Enganti et al. 2018). This leads to the hypothesis that the clock takes the side of ambient temperature rather than light in this signaling system.

### Strong temperature cycles override the influence of light-dark signals on eS6-P

In order to investigate the integration of light and temperature signals, we germinated Arabidopsis seedlings (WT, ecotype Columbia) for 7 days in a long day (LD, 16h light and 8h darkness) light regime at constant temperature (22ºC), which entrains the circadian clock. We then shifted the seedlings to warm-cold (28ºC day and 8ºC night) temperature cycles. Seedlings were harvested over three days, every six hours at ZT0, ZT6, ZT12 and ZT18 (ZT, zeitgeber time, hours after lights-on, **Fig. 1**). Whole cell extracts were prepared and the eS6-P status was measured by immunoblotting with two different phospho-specific antibodies, detecting the prominent phosphorylation sites, phosphoserine S237 and phosphoserine S240.

**Figure 1.**
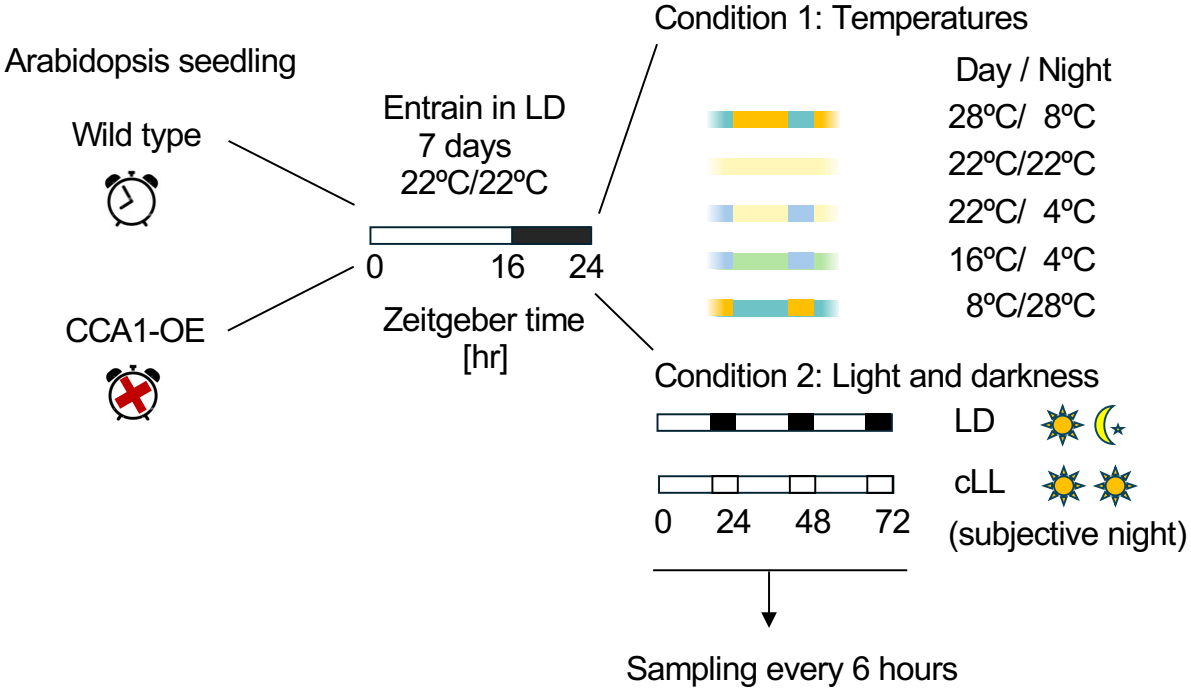
Cartoon of the experimental design. Alt text: Cartoon of the experimental design.

Phosphorylation at both amino acid residues spiked during the cold night and dropped during the warm day (**Fig. 2A-C**). In contrast, in previous experiments under constant temperature (Enganti et al. 2018), as well as reproduced here (**Fig. 3A-C**), eS6-P spiked during the day under the influence of light and darkness.

**Figure 2.**
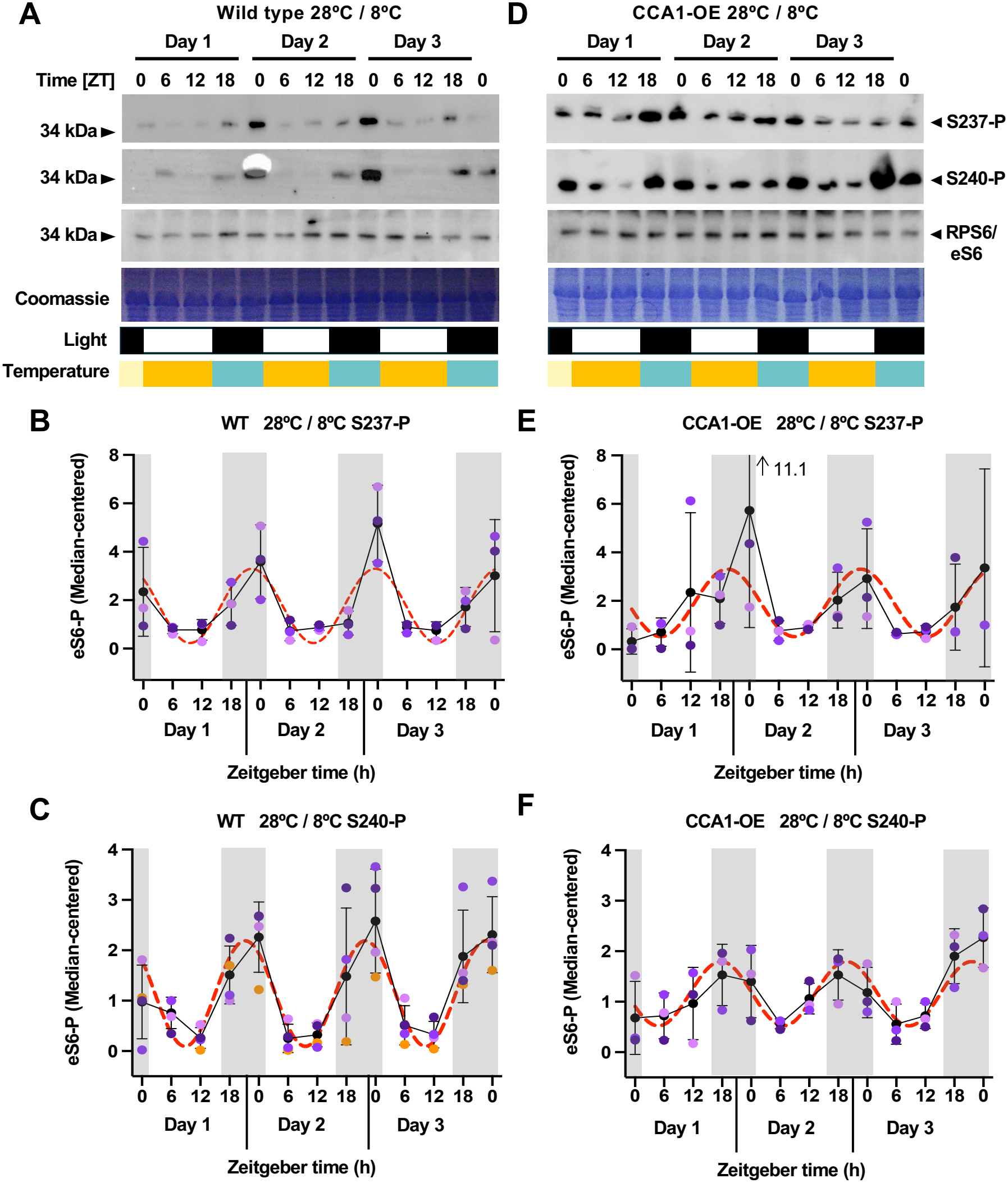
A warm-cold temperature regime generates an eS6-P cycle with a night-peak, not a day-peak. Seedlings were germinated at 22ºC and entrained under long-day (LD). They were then switched to 28°C during the day and 8°C at night for an additional three days. Whole seedlings were sampled every six hours at the indicated zeitgeber times (ZT). **(A** and **D)** Representative immunoblots for eS6 phosphorylation at S237-P and S240-P. A Coomassie stained gel and a blot probed for arrhythmic eS6 protein serve as loading controls. The white and black bars indicate light and darkness at the time of harvest; orange and blue bars indicate warm and cold temperatures, respectively. **(B, C, E, F)** eS6-P signals from multiple biological replicates were quantified, median-centered, and plotted with averages (black circles connected by lines) and standard deviations. The stippled red line is a cosine fit to the data. Gray bars mark periods of darkness. A data value that falls outside the plotted range is marked by an arrow. (**B, C, D)** wild type; (**E, F, G**) clock-deficient CCA1-overexpressor strain (CCA1-OE). Alt text: Representative immunoblots and graphs illustrating replicated data series of eS6 phosphorylation in a light-dark cycle under the temperature regime 28ºC day and 8ºC night.

**Figure 3.**
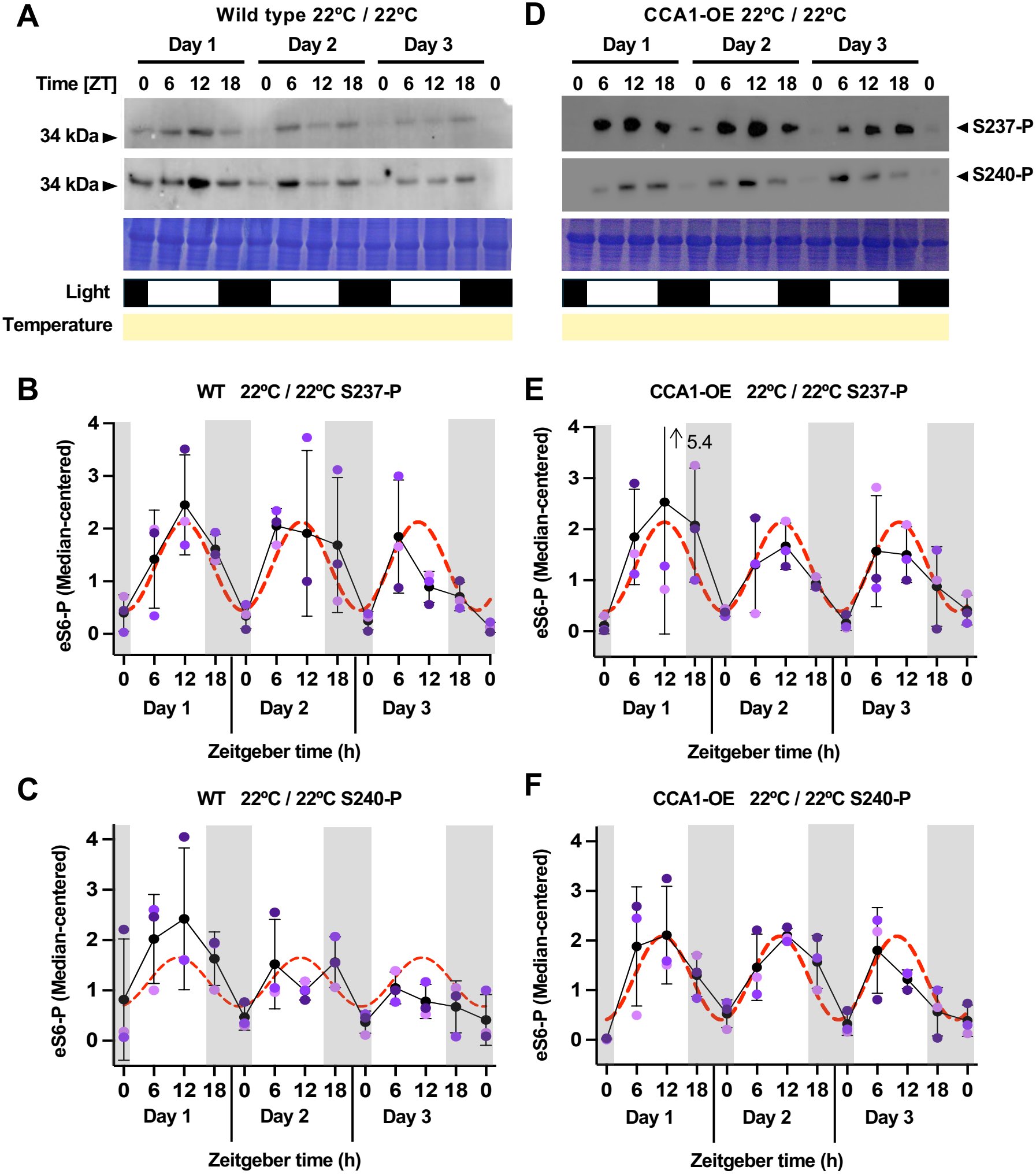
eS6-P dynamics in a light-dark cycle under constant temperature. Wild-type seedlings were germinated at 22ºC, entrained under long-day (LD), and sampled for an additional three days. **(A, D)** Representative immunoblots for eS6 phosphorylation at S237-P and S240-P. Coomassie-stained gels are shown as loading controls. **(B, C, E, F)** Signals from multiple biological replicates are displayed as in Fig. 2. **(A, B, C)** wild type; **(D, E, F**) clock-deficient CCA1-overexpressor strain (CCA1-OE). Alt text: Representative immunoblots and graphs illustrating replicated data series of eS6 phosphorylation in a light-dark cycle under the temperature regime 22ºC day and 22ºC night.

28ºC is an unusually high daytime temperature for Arabidopsis in its growing season throughout much of its natural range. 28ºC triggers a physiological growth response termed thermomorphogenesis (Chung et al. 2020; Johansson et al. 2014; Nishio et al. 2024). However, a cooler temperature cycle with 22ºC during the day and 4ºC at night also delivered the night-peak of eS6-P (**Fig. 4A-C**).

**Figure 4.**
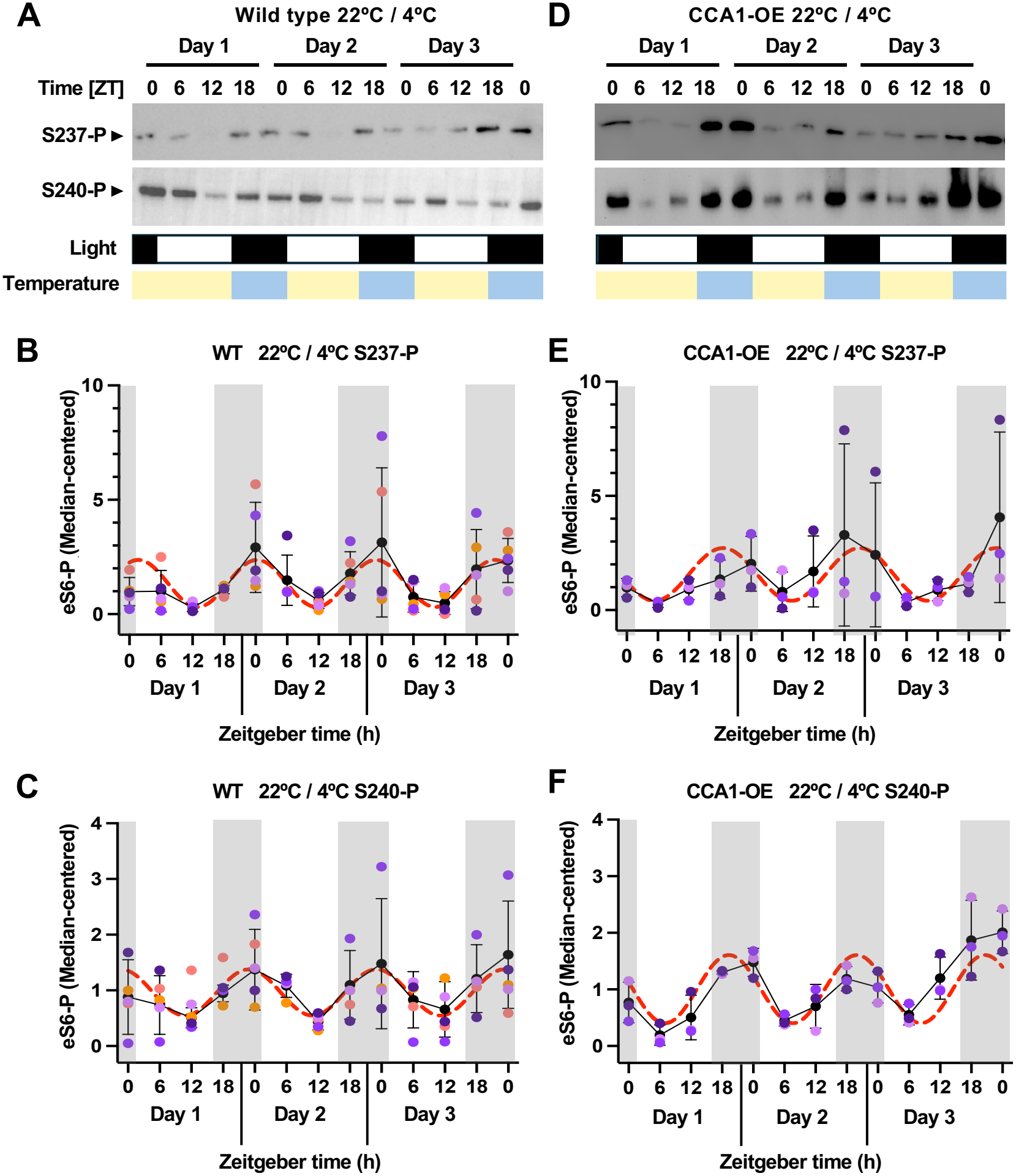
The night-peak of eS6-P is maintained in physiological conditions. Wild-type seedlings were germinated at 22ºC and entrained under long-day (LD). They were switched to 22°C during the day and 4°C at night and sampled for three days. **(A, D)** Representative immunoblots for eS6 phosphorylation at S237-P and S240-P. **(B, C, E, F)** eS6-P signals from three to five biological replicates were quantified, median-centered and plotted with averages and standard deviations. **(A, B, C)** wild type; **(D, E, F**) clock-deficient CCA1-overexpressor strain (CCA1-OE). For details see legend to Fig. 2. Alt text: Representative immunoblots and graphs illustrating replicated data series of eS6 phosphorylation in a light-dark cycle under the temperature regime 22ºC day and 4ºC night.

We employed two different methods to examine the eS6-P signals for rhythmicity. With the Biodare software package (Zielinski et al. 2014), using the MESA algorithm (Maximum entropy spectral analysis), we extracted period length, phase, and amplitude. We also obtained cosine fits to the data using the nonlinear regression function in the commercial software Graphpad Prism. Both methods generally concurred on the degree and confidence of rhythmicity in the data, and the cosine fits are shown as representative in **Fig. 5**.

**Figure 5.**
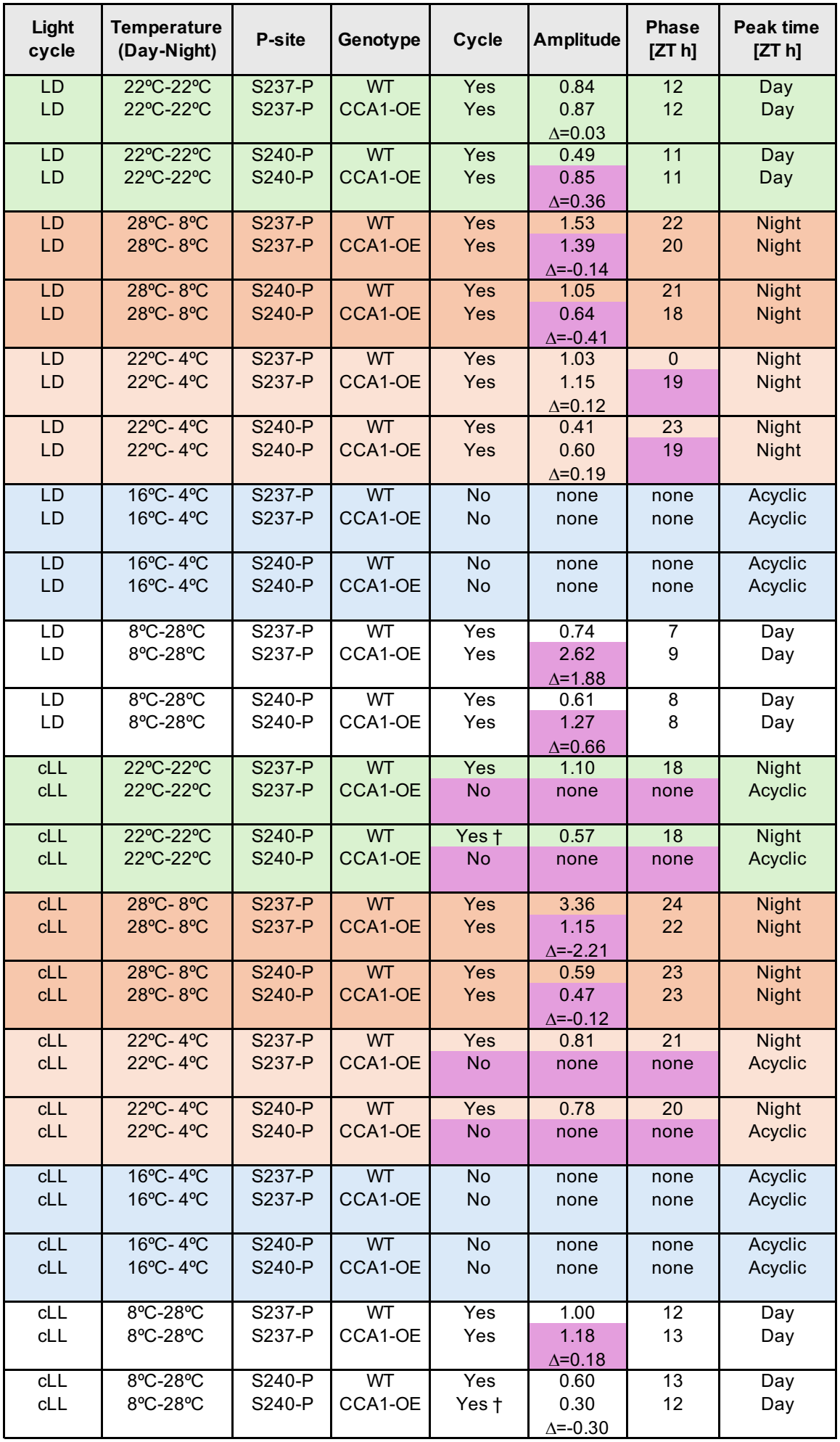
Summary of the empirical rhythms of eS6-P. Cycles were detected by nonlinear (cosinor) regression in Graphpad Prism. In a few cases the rhythm was set manually (labelled †). Δ indicates the difference in the amplitude of the cycle between wild type and CCA1-OE. In cycles with a day peak, a positive Δ indicates that the clock supports the effect of temperature on the eS6-P cycle. In cycles with a night peak, a negative Δ indicates that the clock supports the effect of temperature on the eS6-P cycle. These cases are highlighted in purple when Δ exceeds 10% of the smaller value, also when wild type is cyclic but CCA1-OE is not, and when the phase differs by at least 4 hours. Alt text: A table with color coding to enhance understanding that summarizes rhythmic parameters of eS6-phosphorylation under all experimental conditions described in this article.

To further define what temperature differential is required to override the day peak of eS6-P we exposed seedlings to a variety of other temperature cycles. These experiments were not replicated (**Supplemental Fig. S1A-E**). In these experiments, the strongest temperature differential produced the late-night peak (**Fig. S1A**), while the weakest produced a day-peak (**Fig. S1E**, though with the actual peak late in the day, ZT12-18). Intermediate temperature differentials of 8º to 16º produced intermediate results, a spike at ZT18 in the early night or no clear cycle (**Fig. S1B, C, D**). Taken together, progressively stronger T-cycles progressively delay, rather than advance, the peak of eS6-P.

We next present eS6-P in a moderate temperature cycle of 16ºC days and 4ºC nights. This is a realistic temperature regime, because a daily high of 16ºC and low of 4ºC is commonly encountered in the geographic center of distribution of Arabidopsis when the plants are at the seedling stage (see Methods, Climate data). After averaging four replicates no consistent rhythmicity was observed, whether by visual inspection or cosine fitting (**Fig. 6A-C, Fig. 5**).

**Figure 6.**
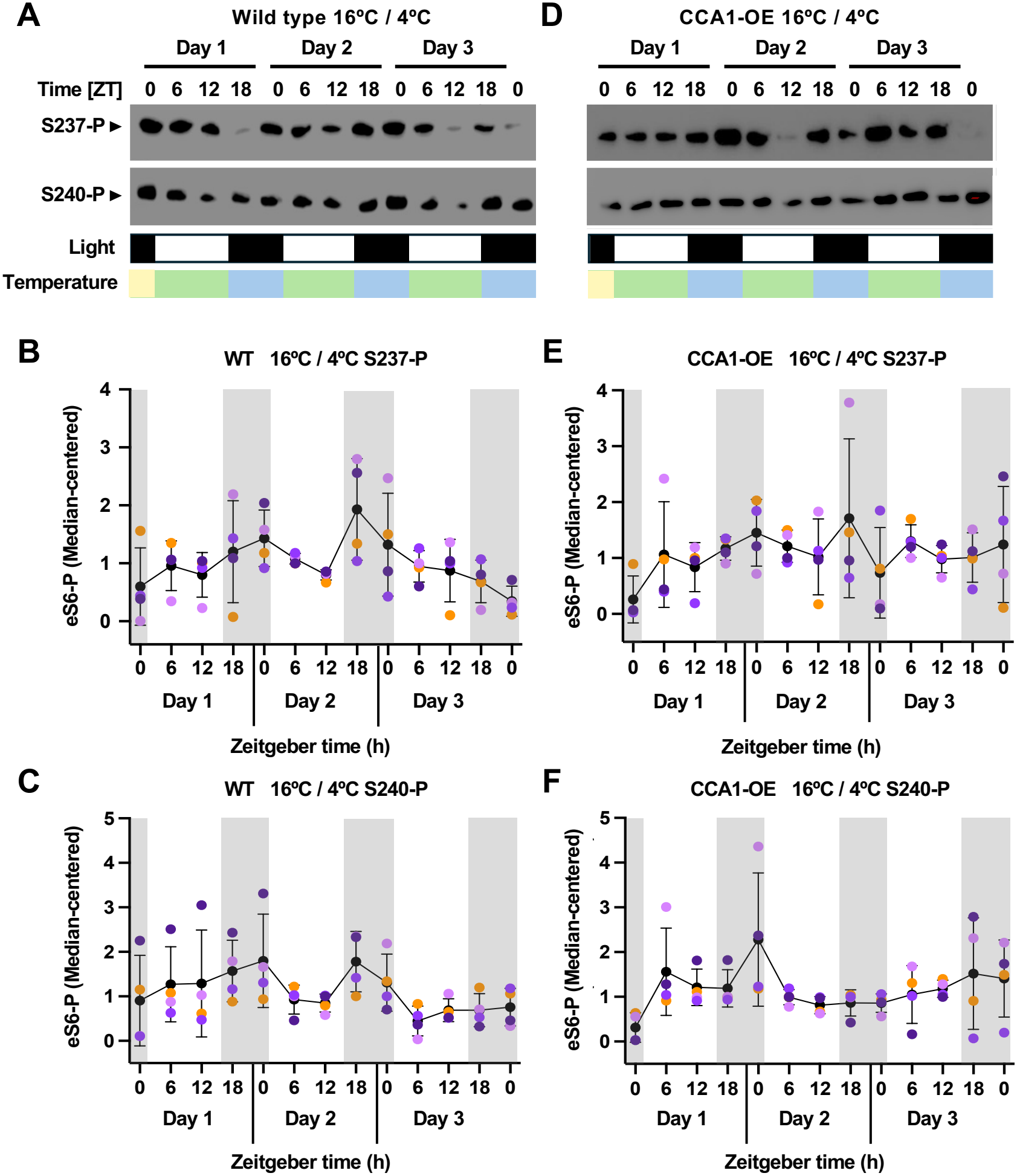
eS6-P is acyclical under a mild but realistic temperature cycle. Wild-type seedlings were germinated at 22ºC and entrained under long-day (LD). They were switched to 16°C during the day and 4°C at night and sampled for three days. **(A, D)** Representative immunoblots for eS6 phosphorylation at S237-P and S240-P. The cartoon below the blots illustrates light-warm and dark-cold periods. **(B, C, E, F)** Signals were quantified, median-centered and plotted with averages and standard deviations from four biological replicates. **(A, B, C)** wild type; **(D, E, F**) clock-deficient CCA1-overexpressor strain (CCA1-OE). For details see legend to Fig. 2. Alt text: Representative immunoblots and graphs illustrating replicated data series of eS6 phosphorylation under the temperature regime 16ºC day and 4ºC night.

Thus, a mild but realistic temperature cycle balanced the influence of light-dark signals. Our data suggest that there may be a nonlinear, thresholding feature of the temperature’s influence on eS6-P. In the following section, we will first examine the influence of the circadian clock with additional experiments. Subsequently, we will explore this interesting feature with a quantitative model in an integrated manner.

### The circadian clock influences how light and temperature signals are combined

Constitutive overexpression of the central oscillator gene, CCA1, disrupts the circadian clock. The CCA1-OE strain has a largely defective (under LD) or essentially failed (under cLL) clock but grows vigorously (Enganti et al. 2018; Matsushika et al. 2002; Missra et al. 2015; Wang and Tobin 1998). By comparison, other clock-deficient mutant strains such as *cca1 lhy* are still rhythmic or chlorotic and dwarfed (Lu et al. 2009; Mizoguchi et al. 2002). The eS6-P patterns in the CCA1-OE strain are displayed in **Fig. 2, 3, 4 and 6, panels D, E and F** for the four core temperature regimes, 28ºC - 8ºC, 22ºC - 22ºC, 22ºC - 4ºC, and 16ºC - 4ºC, respectively. The first three regimes again produced cycles of eS6-P, while the 16ºC - 4ºC regimen did not, approximately reproducing the results in the wild type.

According to published data, the clock on its own produces a mild night-peak of eS6-P with a small amplitude (Choudhary et al. 2015; Enganti et al. 2018), part of the so-called phospho-dawn (Krahmer et al. 2022). We repeated this experiment with plants in continuous light and constant 22ºC. In the wild type eS6-P generally hit its trough at ZT6 and peaked most often around ZT18, i.e. in the early night, albeit with variable amplitude. In CCA1-OE, no 24h cycle was observed, as expected (**Supplemental Fig. S2**). These data tend to confirm that the clock alone exerts a modest influence on eS6-P, promoting eS6-P in the subjective night.

We assessed whether the clock contributes to the eS6-P dynamics under the LD cycle and temperature cycle conditions. If it did, we would expect the following differences in the clock-deficient CCA1-OE strain, as compared to wild type: The day-peak at 22ºC - 22ºC should become stronger (larger amplitude), and the night peaks at 28ºC - 8ºC and 22ºC - 4ºC should become weaker. As indicated in **Fig. 5**, this expectation tended to be supported more often than not: At 22ºC - 22ºC, cycle amplitude became stronger in CCA1-OE; it became slightly weaker at 28ºC - 8ºC, though not at 22ºC - 4ºC. Thus, the influence of the clock was more apparent in the warmer conditions, i.e 28ºC - 8ºC and 22ºC - 22ºC. Altogether, these data suggest that the clock may weigh in on the side of ‘temperature’ rather than ‘light’ in this signaling system.

To explore how temperature, light and clock signals may be integrated into a regulatory system for eS6-P, we considered 234 mathematical models describing distinct plausible circuitries of regulation. In each model, the three signals were combined in a unique way to influence the kinase that catalyzes the phosphorylation of eS6, and/or the phosphatase that catalyzes the dephosphorylation of eS6-P. All models include the known activation of kinase by the light signal (Boix et al. 2024; Pfeiffer et al. 2016), as well as other plausible regulations based on the data. For example, warm temperature and light have the opposite effects on the two reactions, and they are allowed to influence either one reaction or both reactions. Importantly, we considered both OR gates (addition) and AND gates (multiplication forms) of combining signals. We scored each model by randomly sampling parameters, performing simulations and comparing simulations with experimental data under the 10 conditions described above (see Methods). The best overall score of each model was used for model ranking (**Fig. 7A**). We found that the top 13 models that had the highest fitness score captured data from all 10 experimental conditions, showing superior performance than lower ranking models (**Fig. 7A**).

**Figure 7.**
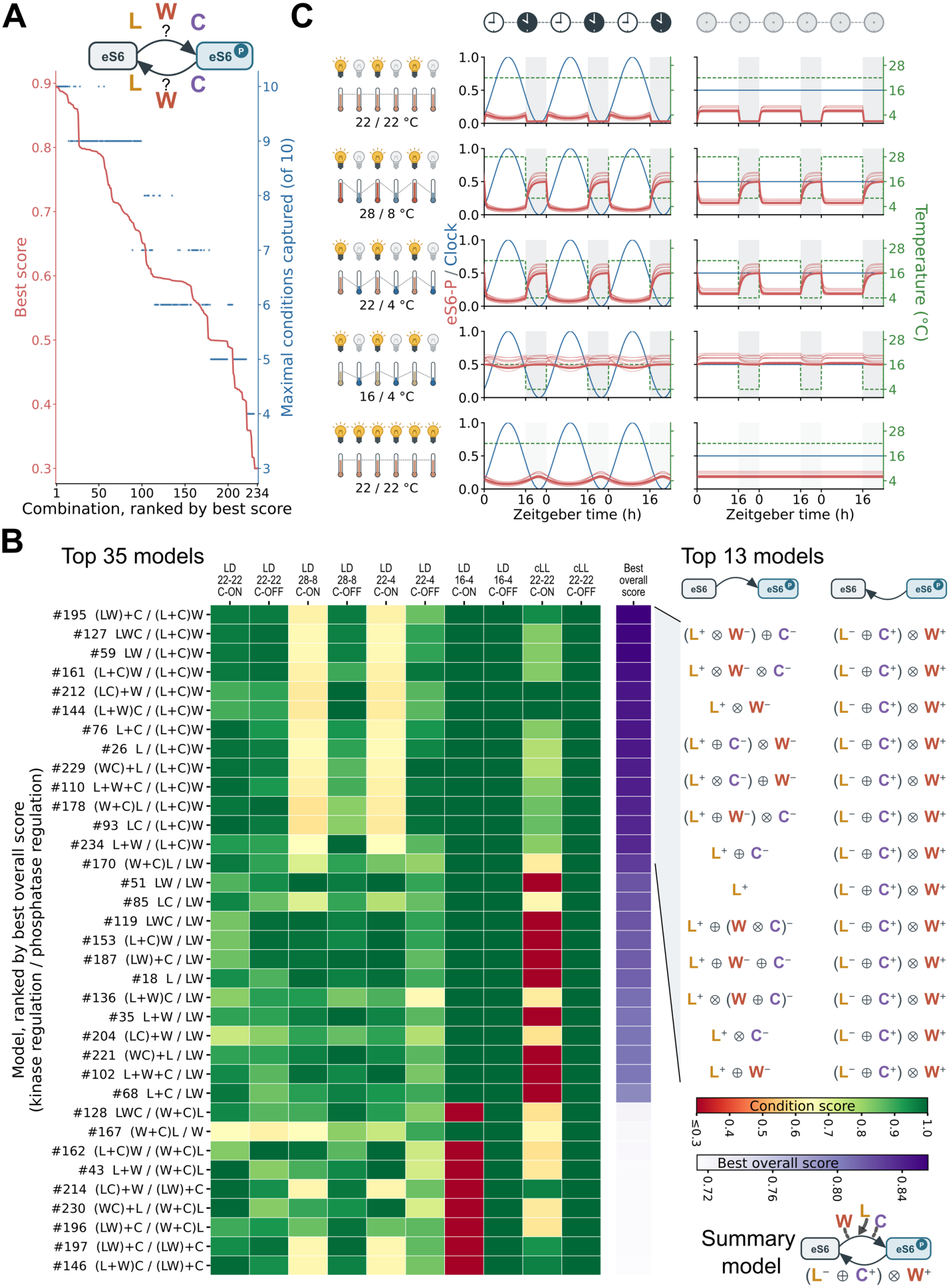
Mathematical models for integration of light, temperature and clock. **(A)** Best overall scores and the maximal captured experimental conditions of 234 models with different regulatory combinations of light, temperature and clock at kinase and phosphatase. **(B)** Left heatmap shows the condition-specific scores of top 35 models. Right diagrams show the regulatory combinations of 3 signals at kinase and phosphatase levels. L: light signal; C: Clock signal (peak in the day); W: warm temperature signal. +/- indicates the form of Hill function (activation/inhibition). Summary model shows a common network diagram for the top 13 models. (**C)** Time course trajectories of top 13 models. Thick curves shows trajectories of the simplest model with only light input on kinase (Model #26). Alt text: Three panels with graphics that illustrate the mathematical model used to infer the signaling architecture that integrates light, temperature and clock signals at the level of eS6 phosphorylation. The figure describes how the model was constrained and optimized and how competing models were evaluated.

Among the top 13 models, we found a common regulatory combination of additive and multiplicative forms that integrates light, clock and temperature effects on phosphatase, but they differ in the modes of kinase regulation (**Fig. 7B**). In the common phosphatase regulation shared by all top models, an inhibitory light signal (L) combines with clock signal (C) in an additive manner (OR gate), and the combined signal multiplies with a warm temperature signal (W, AND gate) (**Fig. 7B**. Summary Model). Note that the warm temperature signal here is a mathematical expression whose value can rise with temperature: the actual sensing mechanism can be either through cold or warm temperature and they would produce the same signal-response curve (see Methods). Interestingly, without the unique phosphatase-level signal integration, the models were unable to fit both the non-oscillatory data at 16ºC - 4ºC and the oscillatory data at 22ºC - 22ºC simultaneously (**Fig. 7B**). We found that the warm temperature factor had a threshold close to 22ºC, which allows the oscillatory effects of light and clock around and above that temperature but not below it. The multiplicative form with the warm temperature signal therefore effectively produces a ‘thermal-licensing’ mechanism (see Discussion on an explanation on why this mechanism does not work with kinase regulation). In contrast to the phosphatase regulation, the top performing models had similar fitness performance even though their regulations at the kinase are diverse (**Fig. 7C**). Furthermore, removing individual inputs’ cyclic dynamics from kinase had smaller effects compared to removing input dynamics from phosphatase (**Supplemental Figure S3**). This shows that our datasets had a strong constraint on phosphatase regulation but were permissive in terms of kinase regulation. We therefore used the model whose kinase is regulated only through light as a representative top-performing model (**Fig. 7C**, thick curves). In summary, our model suggests a unique mechanism for regulating the dynamics of eS6-P under multiple conditions: warm temperatures control both light and clock at the phosphatase level via a threshold-based, multiplicative regulation.

### The circadian clock supports the influence of cold temperature on eS6-P

Because temperature had appeared as a major influence on eS6-P, next, we examined the role of the clock on T-driven cycles in continuous light (cLL). In the 28ºC - 8ºC temperature cycle, the amplitude of the eS6-P cycle was larger in clock-enabled wild type than in the clock-deficient CCA1-OE strain (**Fig. 8A-F, Fig. 5**). In addition, in the 22ºC - 4ºC temperature cycle eS6-P was still rhythmic in wild type, but no rhythmicity was detected in CCA1-OE (**Fig. 9A-F, Fig. 5**). These results further support the notion that the circadian clock supports eS6-P synergistically with (cold) temperature. Again, in the 16ºC - 4ºC temperature cycle, eS6-P did not cycle in either wild type or CCA1-OE (**Fig. 10A-F**).

**Figure 8.**
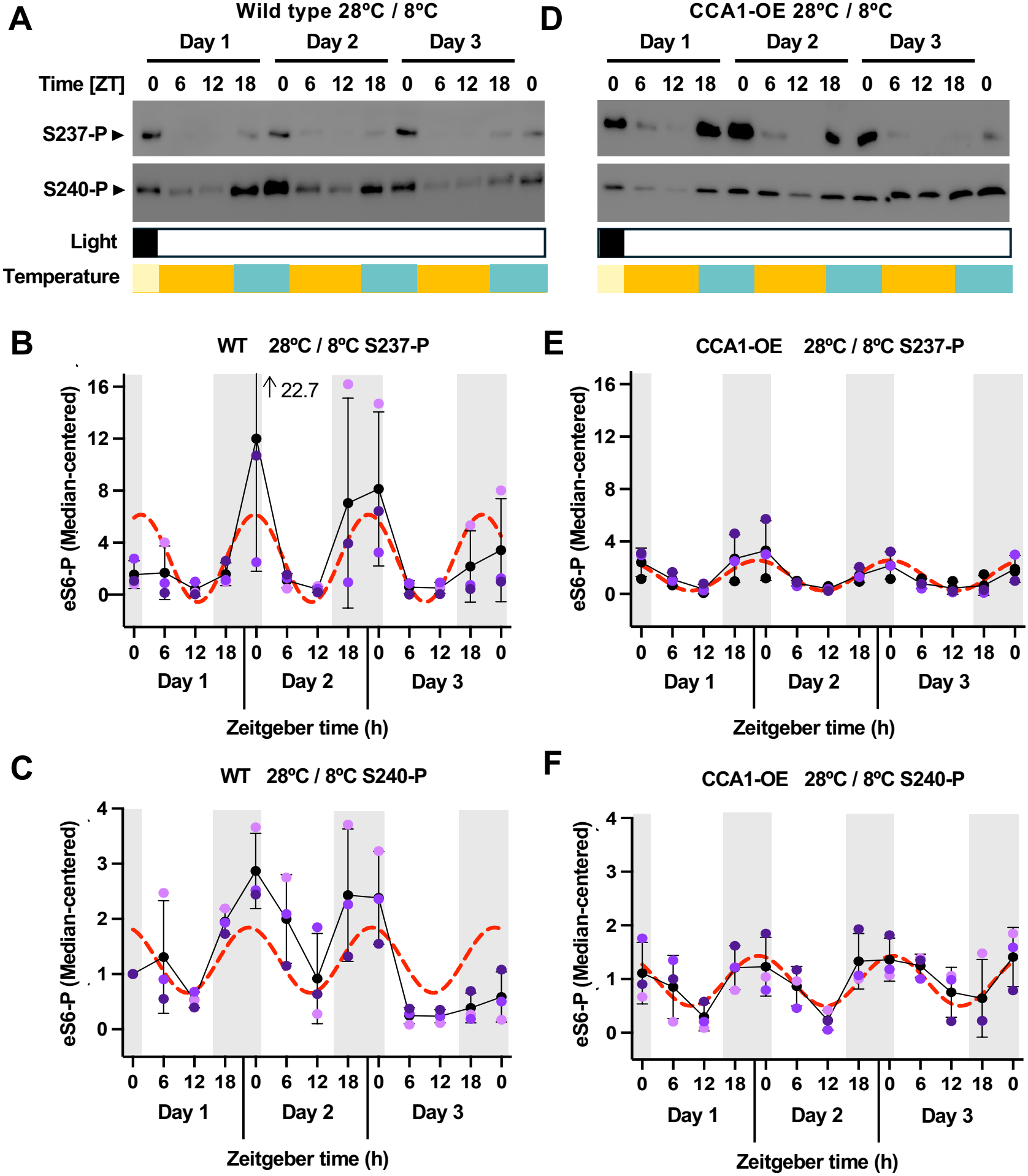
The temperature cycle drives a night-phase rhythm in eS6-P. Wild-type and CCA1-OE seedlings were germinated at 22ºC and entrained under long-day (LD) conditions. They were then switched to 28°C during the day and 8°C at night for an additional three days under continuous light. **(A,D)** Representative immunoblots showing eS6 phosphorylation at S237-P and S240-P in WT and CCA1-OE seedlings. The bars below the blots indicate light–dark cycles and corresponding warm (28°C) and cold (8°C) temperature phases. **(B, C, E, F)** Signals from three biological replicates were plotted with averages and standard deviations. Light grey shading indicates subjective night periods. **(A, B, C)** wild type; **(D, E, F**) clock-deficient CCA1-overexpressor strain (CCA1-OE). For details see legend to **Fig. 2**. Alt text: Representative immunoblots and graphs illustrating replicated data series of eS6 phosphorylation in continuous light under the temperature regime 28ºC day and 8ºC night.

**Figure 9.**
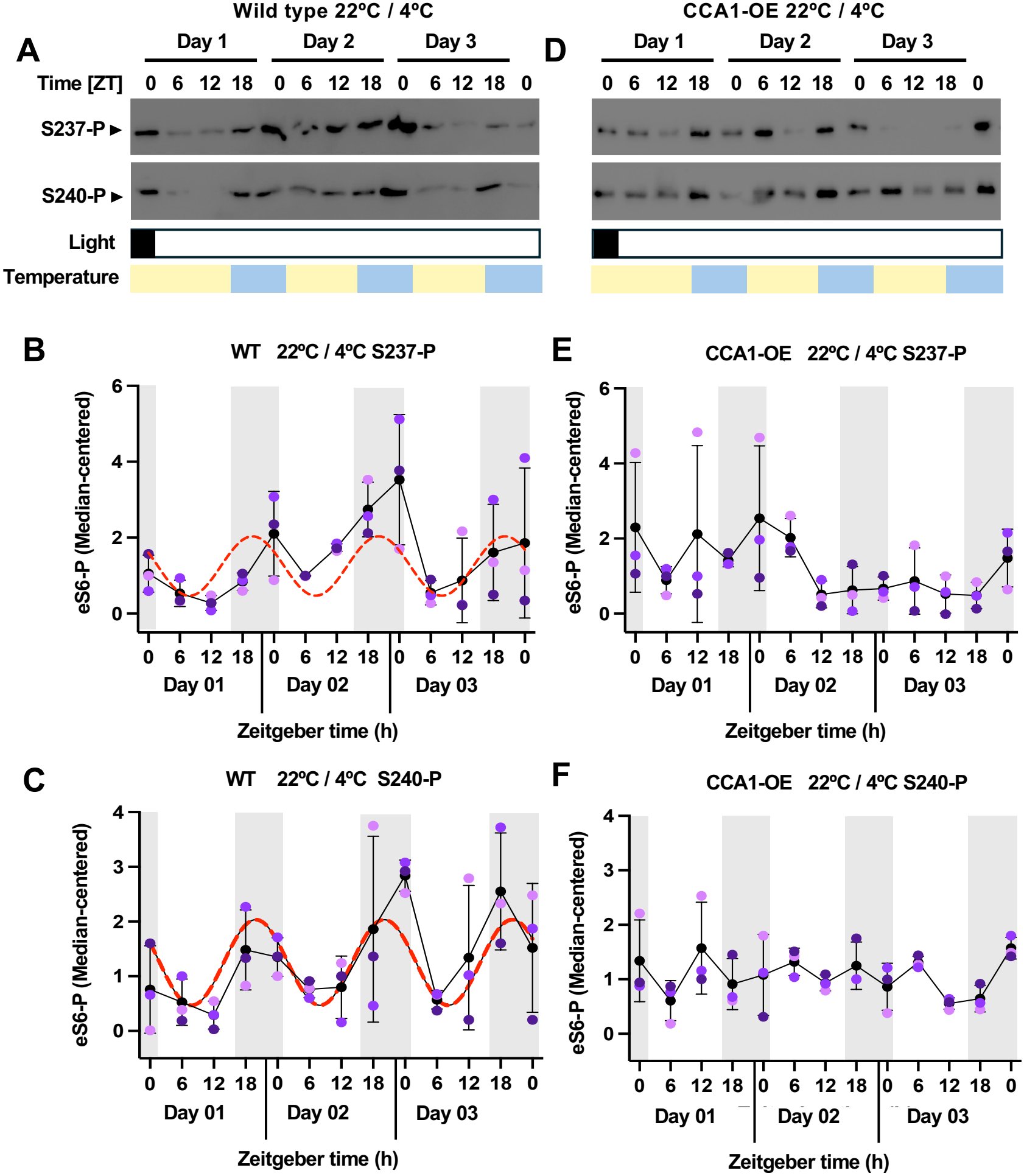
Temperature cycle alone drives weak eS6-P rhythmicity that depends on the circadian clock. Wild-type and CCA1-OE seedlings were germinated at 22ºC and entrained under long-day (LD) conditions. They were then switched to 22°C during the day and 4°C at night for an additional three days under continuous light. **(A, D)** Representative immunoblots showing eS6 phosphorylation at S237-P and S240-P in WT and CCA1-OE seedlings. The bars below the blots indicate light–dark cycles and corresponding warm (22°C) and cold (4°C) temperature phases. **(B, C, E, F)** Signals from three biological replicates were plotted with averages and standard deviations. Light grey shading indicates subjective night periods. **(A, B, C)** wild type; **(D, E, F**) clock-deficient CCA1-overexpressor strain (CCA1-OE). For details see legend to **Fig. 2**. Alt text: Representative immunoblots and graphs illustrating replicated data series of eS6 phosphorylation in continuous light under the temperature regime 22ºC day and 4ºC night.

**Figure 10.**
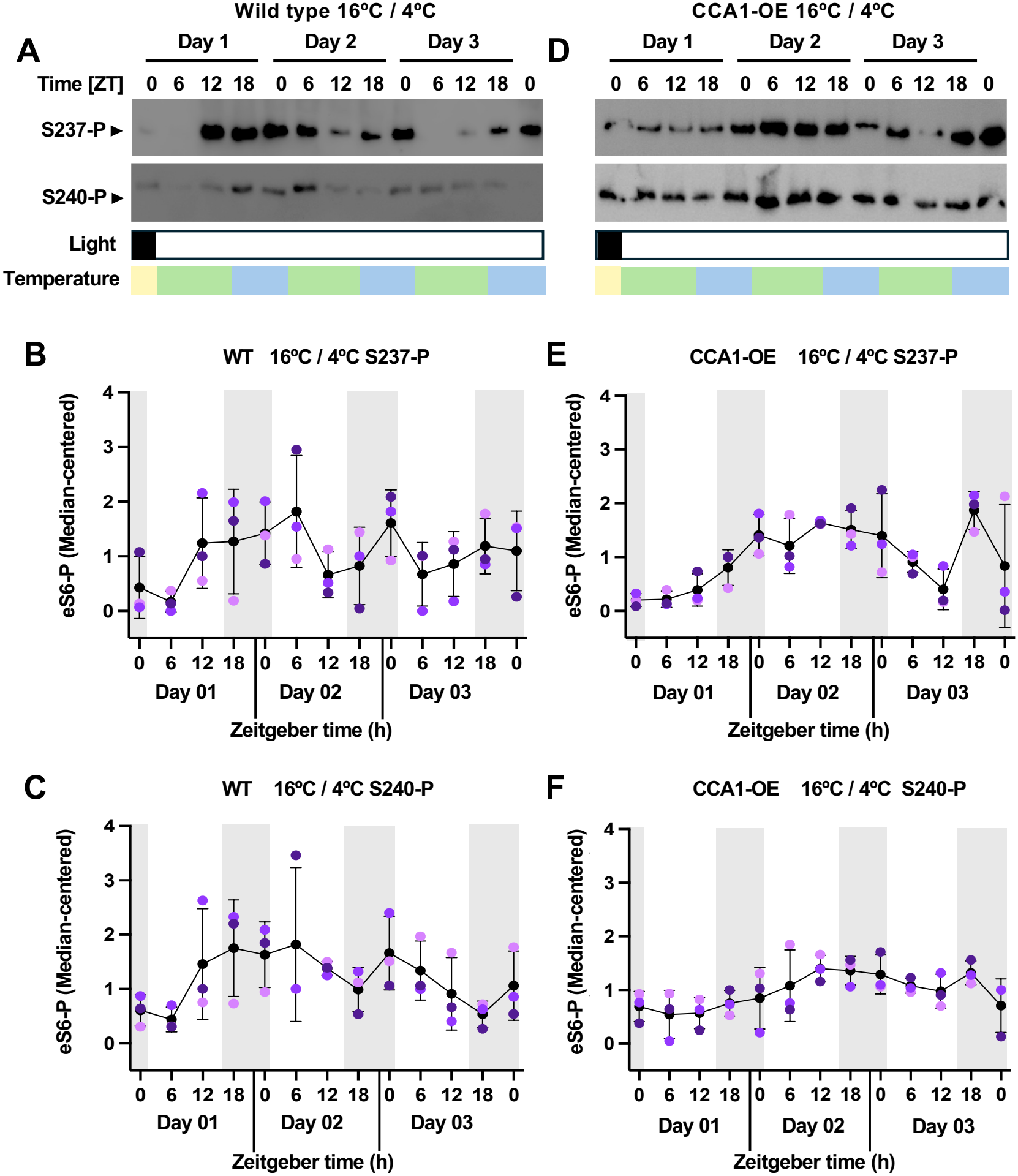
A moderate temperature cycle at cool temperature fails to drive eS6-P rhythmicity. Wild-type and CCA1-OE seedlings were germinated at 22ºC and entrained under long-day (LD) conditions. They were then switched to 16°C during the day and 4°C at night for an additional three days under continuous light. **(A,D)** Representative immunoblots showing eS6 phosphorylation at S237-P and S240-P in WT and CCA1-OE seedlings. The bars below the blots indicate continuous light periods and corresponding warm (16°C) and cold (4°C) temperature phases. **(B,C,E,F)** Signals from three biological replicates were quantified, median-centered, and plotted with averages and standard deviations. Light grey shading indicates subjective night periods. **(A, B, C)** wild type; **(D, E, F**) clock-deficient CCA1-overexpressor strain (CCA1-OE). For details see legend to **Fig. 2**. Alt text: Representative immunoblots and graphs illustrating replicated data series of eS6 phosphorylation in continuous light under the temperature regime 16ºC day and 4ºC night.

We found that our top performing models captured data from the six new conditions that we tested experimentally, except for the non-rhythmic pattern in the 22ºC - 4ºC temperature cycle and CCA1-OE under cLL (**Supplemental Figure S4A, Supplemental Figure S5**). By narrowing the range of the temperature effect threshold and allowing it to vary slightly between LD and cLL conditions, we found that the models’ performance improved (**Supplemental Figure S4B**).

### The clock does not gate the plant’s eS6-P response to temperature

Evidently, temperature and light exert strong influences on eS6-P, while the effect of the clock alone is more subtle. Our data and modeling so far supported the notion that the clock takes the side of ‘temperature’ rather than ‘light’ in this signaling system, given that the temperature-driven cycles of eS6-P are more robust in the presence of the clock than in its absence.

We wanted to specifically address the question whether the role of the clock in this system is to ‘gate’ a response to temperature. Certain responses to temperature are known to be gated by the clock, meaning that the plant’s response to (warm) temperature is stronger during the subjective night, when warm temperatures are particularly unusual, as compared to the daytime, when warm temperature is expected (Bonnot et al. 2023). We already know that the plant responds robustly to warm temperature during the day (and cold at night) (**Fig. 2** and **Fig. 8**), hence no canonical gating is happening. But we could surmise that the clock may gate T-response noncanonically: The clock may prevent heat from reducing eS6-P during a warm subjective night. One way to test this idea is to examine eS6-P levels in an inverse temperature cycle, that is, 8ºC during the day and 28ºC during the night. With our top performing models, which do not contain a gating regulation from clock (**Fig. 7**), we found that the eS6-P decreases during the night and increases robustly during the day (**Supplemental Figure S4C**). To validate this prediction, we measured eS6-P levels under the same inverse temperature cycle (**Fig. 11 and 12**). Consistent with the simulation, this inverse T-cycle produced a robust ‘inverse’ response in eS6-P in the wild type. eS6-P dropped during the night and rose during the day. Therefore, the clock does not gate the response to temperature in this system. Moreover, if there was gating, the clock-enabled wild type might muffle the response to temperature, while clock-deficient CCA1-OE might amplify it. We did not observe this in the inverse T-cycle (**Fig. 11** and **Fig. 12**).

**Figure 11.**
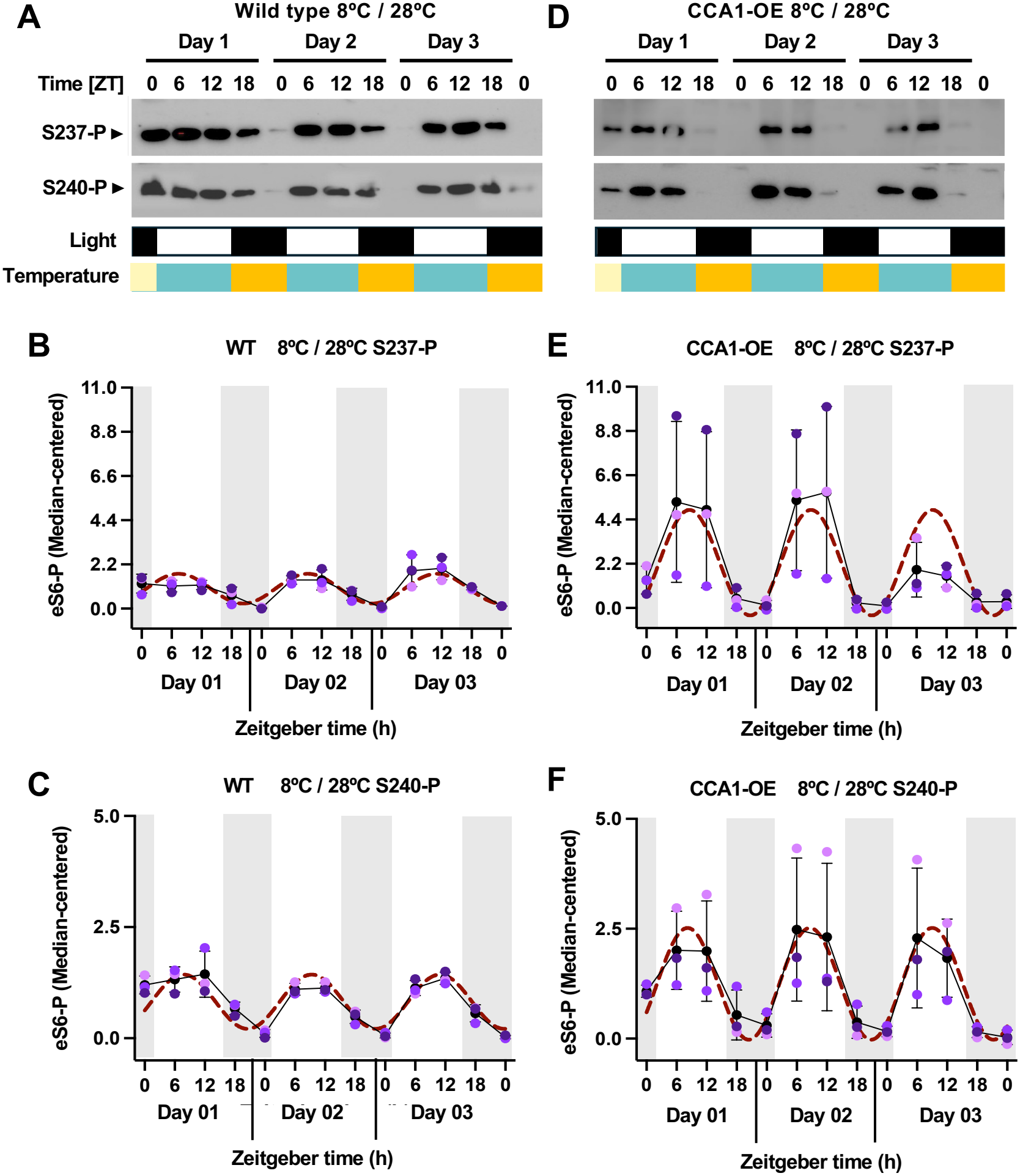
An inverse temperature cycles overlaid on a light–dark cycle supports strong eS6-P rhythmicity with a day peak. Wild-type seedlings were germinated at 22ºC and entrained under long-day (LD). They were switched to 8°C during the day and 28°C at night and sampled for three days. **(A,D)** Representative immunoblots for eS6 phosphorylation at S237-P and S240-P. The cartoon below the blots illustrates light but cold and dark but warm periods. **(B,C,E,F)** Signals from three biological replicates were median-centered and plotted with averages and standard deviations. Grey shading indicates subjective night periods. **(A,B,C)** wild type; **(D,E,F**) clock-deficient CCA1-overexpressor strain (CCA1-OE). For details see legend to **Fig. 2**. Alt text: Representative immunoblots and graphs illustrating replicated data series of eS6 phosphorylation in a light-dark cycle under the inverse temperature regime 8ºC day and 28ºC night.

**Figure 12.**
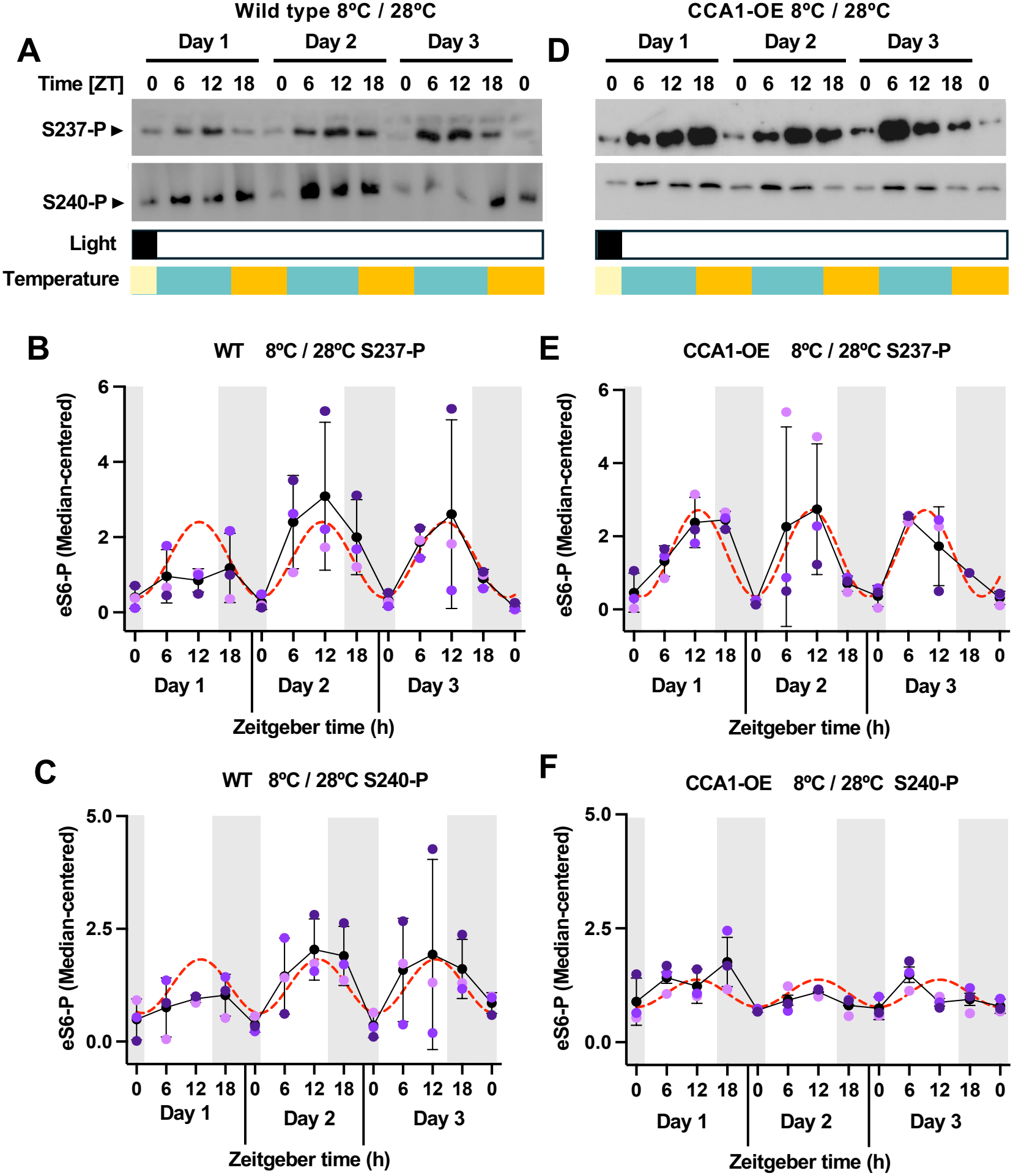
An inverse temperature cycles maintains eS6-P rhythmicity. Wild-type and CCA1-OE seedlings were germinated at 22ºC and entrained under long-day (LD) conditions. They were then switched to 8°C during the day and 28°C at night for an additional three days under continuous light. **(A,D)** Representative immunoblots showing eS6 phosphorylation at S237-P and S240-P in WT and CCA1-OE seedlings. The bars below the blots indicate light–dark cycles and corresponding cold day (8°C) and warm night (28°C) temperature phases. **(B,C,E,F)** Signals from three biological replicates were median-centered and plotted with averages and standard deviations. Light grey shading indicates subjective night periods. **(A,B,C)** wild type; **(D,E,F**) clock-deficient CCA1-overexpressor strain (CCA1-OE). For details see legend to **Fig. 2**. Alt text: Representative immunoblots and graphs illustrating replicated data series of eS6 phosphorylation in continuous light under the inverse temperature regime 8ºC day and 28ºC night.

## Discussion

### The clock helps to integrate light and ambient temperature signals

Our analysis established how two ambient environmental cues, the light-dark environment, and fluctuating temperature, are integrated at the level of cellular signaling. The phosphorylation of the ribosomal protein eS6 served as an attractive model system because the two signals that boost phosphorylation, light and cold temperature, typically do not coincide. Instead, light and temperature act incoherently on eS6-P. Our data from clock-deficient plants showed that strong temperature fluctuations (e.g. 28ºC day and 8ºC at night) outcompete the effect of light and darkness.

The incoherent relationship between light and temperature then offered the opportunity to test whether and how the circadian clock might adjudicate between the contrasting signals. The circadian clock generally took the side of ‘temperature’, given that the clock alone drives a mild night peak of eS6-P. The effect of the clock was weak when tested individually, under free-running conditions, but was evident in other ways. First, the clock often boosted the amplitude of the eS6-P cycle when the cycle peaked at night, and it depressed the amplitude when the cycle peaked during the day. Second, in the 22ºC-4ºC temperature regime in continuous light, the eS6-P cycle was clock-dependent. We therefore conclude that the clock can function as a proxy for temperature rather than light. This is uncommon, but not unprecedented, in Arabidopsis. For comparison, the *COR27* and *COR28* genes are induced by cold, and the clock boosts their expression with a peak at dusk. In contrast, light appears to boost *COR27/28* expression in the morning, as evident in the clock-deficient *cca1 lhy* mutant (Li et al. 2016).

Interestingly, in the 16ºC-4ºC temperature regime eS6-P was no longer seen to be cycling under any light or temperature condition, even though all three inputs were rhythmic. The absence of an eS6-P cycle under this condition is an important finding when we consider that Arabidopsis is a ‘spring annual’. Of the five temperature regimes explored in this project, the seedling of Arabidopsis is most likely to encounter the 16ºC-4ºC temperature regime. Given the minimal amplitude of the eS6-P cycle under a natural temperature cycle, we propose that the eS6-P serves as a gauge that integrates opposing environmental signals with the help of the circadian clock.

In our hands, eS6-P routinely varied considerably between replicates and over time. Even under constant conditions (clock-deficient, cLL, 22ºC-22ºC) or in the 16-4 temperature regime, where no rhythm was detected, eS6-P could be quite erratic, drifting up and down. Often, these fluctuations affected both S240-P and S237-P similarly. eS6-P is sensitive to many other signals, for example sugars, auxin, and hypoxia. We suspect that some of this variation stems from other biological variables, rather than just technical variation, perhaps competition for nutrients in the medium, or residual microbes that survived the seed sterilization and were not visible to the naked eye.

### Merit of the mathematical model

The mathematical model was able to match all qualitative features of eS6-P dynamics (rhythmic or acyclic, night peak or day peak) and some quantitative features (amplitude) across all combinations of two genotypes, two photoperiods, and five temperature regimes. The model is biochemically inspired, given that we conceptualize eS6-P as fully determined by kinase and phosphatase activities. The single known kinase for eS6 is well known as the S6 kinase. While the phosphatase activity for eS6 has not been named, it is okadaic acid-sensitive (Williams et al. 2003), and hence rate-limiting. Therefore it stands to reason to include the phosphatase in our model. Interestingly, our model suggested a non-trivial signal integration form at the phosphatase arm through a thermal-licensing mechanism. In this mechanism, low temperature eliminates the effects of both light and clock through multiplication by a low value of the temperature regulatory signal (close to 0), whereas high temperature (i.e. a temperature signal close to 1) permits both. Based on our data that show opposing effects of warm temperature and light, this mechanism cannot work at the kinase arm, because a permissive level of the temperature signal (e.g. 1) at low temperature has to be assumed for kinase regulation according to data, but this model would fail to reproduce the noncylic pattern of eS6-P under 16ºC-4ºC conditions. The thermal-licensing mechanism therefore is unique to phosphatase regulation.

We followed best practices by keeping the model as simple as possible. The model was successful with light, clock, and temperature being independent influences; no conditional terms, that is ‘if’ statements, were needed. The most parsimonious models inferred light and clock to be additive. This circuit structure accommodated that the effect of the clock was generally subtle as compared to the effect of light. The models also inferred temperature to multiply the sum of light and clock. According to this circuit structure, the repression of eS6-P by warmth is understood as an induction of phosphatase activity. This occurred in the light, but was amplified when phosphatase was already boosted by darkness. Accordingly, eS6-P dropped most sharply and quickly in the warm, dark night under the 8ºC-28ºC inverse temperature cycle (**Fig. 11**).

Models of responses of seedlings to light, temperature, or the clock have a rich history. Such models often simulate hypocotyl elongation or other responses at the scale of development (Johansson et al. 2014; Nieto et al. 2022), or gene expression (Nishio et al. 2024), and very often they model the circadian clock itself (Avello et al. 2019; Gould et al. 2013; Ohara et al. 2015). This model and one earlier, independently formulated one (Panchy et al. 2020) distinguish themselves because they simulate a signal transduction event, an immediate response of the signaling architecture that may not be influenced by gene expression or growth.

### How does the clock influence TOR signaling?

Numerous papers have shown the clock influencing TOR activity in animals (Cao 2018; Khapre et al. 2014; Lakin-Thomas 2023; Ramanathan et al. 2018; Wu et al. 2019). With the disclaimer that eS6-P only reports on the S6 kinase branch of TOR activity, in our hands, the effect of the clock on TOR activity was decidedly modest as compared to the effects of light and temperature. In addition, mathematical modeling suggested that the clock mainly operates on the dephosphorylation rather than the phosphorylation of eS6. Our results are broadly consistent with the rather more sparse plant data that explore the role of photoperiod and the clock on TOR and S6K gene expression. Specifically, in long-day, S6K-P (TOR-activated S6K) is higher at ZT18-ZT6 than at ZT9-ZT15 (Boix et al. 2024), which approximately coincides with the rise in eS6-P during the morning and drop later in the day. However, these S6K gene expression and S6K-P data alone do not fully explain the dynamics of eS6-P. Our data and model imply that light, clock, and temperature mainly cooperate to dephosphorylate eS6. We did not need to invoke separate inputs of temperature or the clock on the kinase side of the pathway, notwithstanding that heat shock at 37ºC will depress S6K-P (Turck et al. 1998). Thus, the kinase side may be independent of temperature and the clock under our long-day conditions. This is in keeping with the S6K gene expression and S6K-P data.

### Implications for eS6-P function, translation, and plant growth and development

Given that plants lacking near all of the C-terminal eS6-P complete their life cycle successfully at 22ºC (Dasgupta et al. 2024)the integration of the signals being described here may be a way to fine tune translation activity on specific mRNAs (Mancera-Martinez et al. 2021), support polysome loading at specific stages of plant development (Cho et al. 2026), under varying temperatures, or it may regulate other more indirect outputs of eS6-P, such as mRNA levels governing cell division (Dasgupta et al. 2024).

## Materials and Methods

### Arabidopsis strains and experimental conditions

*Arabidopsis thaliana* wild-type Columbia (Col-0) and the clock-deficient *CCA1*-overexpressing line (CCA1-OE) (Wang and Tobin 1998) were used in this study. Seeds were surface-sterilized, sown onto solid ½-strength Murashige and Skoog salts (MP Biomedicals #2633024) containing 0.5 g/L MES buffer, pH 5.7 and 0.8% (w/v) phytoagar without sucrose, and stratified in darkness at 4°C for 2 days. Seedlings were grown for 7 days under long-day conditions (16 h light/8 h dark) at a constant temperature of 22°C and light intensity of 70 µE·m^−2^·s^−1^. Seeds were on square Petri dishes that were positioned vertically. Following entrainment, seedlings were shifted to one of two light conditions; the same light-dark (LD) cycle (16/8h), or continuous light (cLL). Under each light condition, seedlings were exposed to one of five different temperature regimes for 3 days. The seedlings were collected every 6 h at ZT0 (before lights-on), ZT6, ZT12, and ZT18. The temperature shift took about 20 minutes and initiated at the same time as the change in light condition.

### Immunoblot analysis

Entire seedlings were harvested and frozen in liquid nitrogen. The tissue was ground under liquid nitrogen using a pre-chilled mortar and pestle or using metal beads and a bead shaker. For each sample, total protein was extracted from 500 mg of ground tissue, which was resuspended in 250 µL of protein extraction buffer (PEB; 25 mM Tris-HCl pH 7.5, 75 mM NaCl, 5% glycerol, 0.05% NP-40, 0.5 mM EDTA, and 2 mM DTT). Before use, PEB buffer was supplemented with 1× Halt protease and phosphatase inhibitor cocktail, EDTA-free (Thermo Scientific, #78443). Cell debris was removed by centrifugation at 15,000 rpm for 10 minutes at 4°C. Soluble protein was quantified by the Bradford assay using Coomassie Plus reagent (Thermo Scientific, #23200).

First, 50 µg of total protein was separated on 15% SDS-PAGE gels. The proteins were transferred to polyvinylidene difluoride membranes (PVDF, Millipore #IPFL00010). Transferred protein membranes were blocked with non-fat dry milk and then probed with primary antibody, either phospho-specific anti-eS6 S237-P rabbit polyclonal IgG (dilution 1:5000) or anti-eS6 S240-P rabbit polyclonal IgG (dilution 1:5000) or anti-eS6 rabbit polyclonal antiserum (dilution 1:2500) (Enganti et al. 2018). The secondary antibody was goat anti-rabbit IgG coupled to horse radish peroxidase, 1:2500 (Vector Labs Inc.). Chemiluminescent antibody signal was detected using Super Signal West Pico PLUS (Thermo Scientific, #34577) or Femto (Thermo Scientific, #34095) substrates and imaged on a ChemiDoc system (Bio-Rad).

### Western blot quantification and rhythm analysis

Immunoblot signals were quantified from unsaturated original 16-bit tif images using ImageJ/Fiji software largely as described (Enganti et al. 2018). Signal intensities were measured using identical area settings for each protein band across all lanes of the gel, and background intensity, measured from a blank region of the same membrane, was uniformly subtracted from every signal. For each biological replicate, background-corrected S237-P and S240-P values over the time course were median-centered. Values from 3-4 biological replicates were then averaged at each of the 13 time points and plotted using GraphPad Prism Software.

Period, phase, and amplitude were estimated using BioDare2 (Zielinski et al. 2022; Zielinski et al. 2014) with the maximum entropy spectral analysis (MESA) algorithm applied to linearly detrended data, specifying an expected period range of 18–34 hours. To visualize rhythms, a cosine function, Y = A·cos (2π(X − φ)/T) + D, was fitted to the averaged data by nonlinear regression in GraphPad Prism, using the BioDare parameters for A, φ, and T as starting values. In this equation, A represents the amplitude, φ the phase, T the period, and D the mesor (rhythm-adjusted mean). Data series with a period length between 22h and 26h, an amplitude whose 95% confidence interval stayed above 0, and an R^2^ regression coefficient > 0.3 were considered rhythmic and assigned a cycle in Table 1.The fitted curves are shown as red lines in the corresponding figures.

**Table 1.**
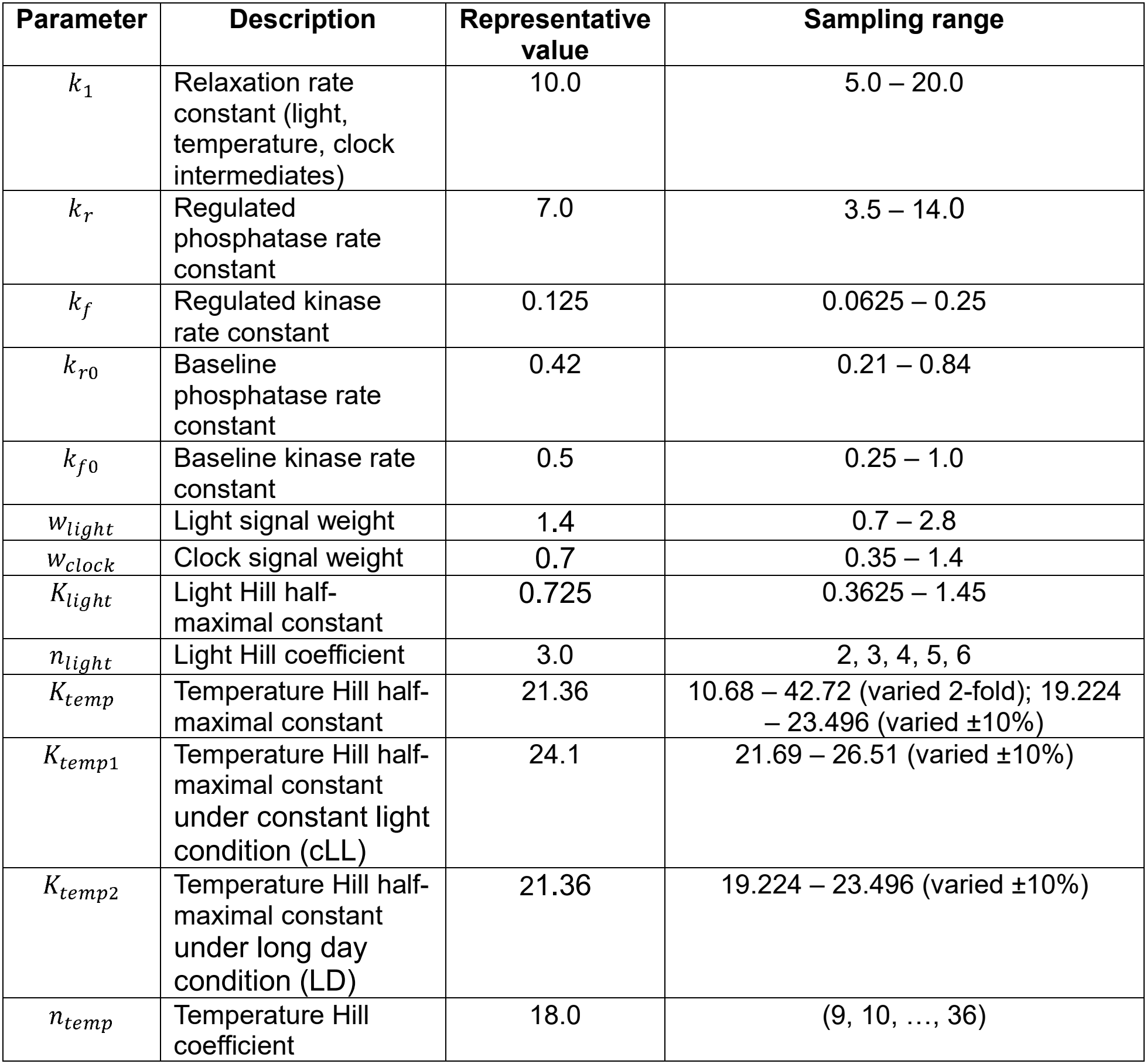
Model parameters, descriptions, and sampling ranges.

| **Parameter** | **Description** | **Representative value** | **Sampling range** |
|---|---|---|---|
| *k*<sub>1</sub> | Relaxation rate constant (light, temperature, clock intermediates) | 10.0 | 5.0 – 20.0 |
| *k*<sub>*r*</sub> | Regulated phosphatase rate constant | 7.0 | 3.5 – 14.0 |
| *k*<sub>*f*</sub> | Regulated kinase rate constant | 0.125 | 0.0625 – 0.25 |
| *k*<sub>*r*0</sub> | Baseline phosphatase rate constant | 0.42 | 0.21 – 0.84 |
| *k*<sub>*f*0</sub> | Baseline kinase rate constant | 0.5 | 0.25 – 1.0 |
| *w*<sub>*light*</sub> | Light signal weight | 1.4 | 0.7 – 2.8 |
| *w*<sub>*clock*</sub> | Clock signal weight | 0.7 | 0.35 – 1.4 |
| *K*<sub>*light*</sub> | Light Hill half-maximal constant | 0.725 | 0.3625 – 1.45 |
| *n*<sub>*light*</sub> | Light Hill coefficient | 3.0 | 2, 3, 4, 5, 6 |
| *K*<sub>*temp*</sub> | Temperature Hill half-maximal constant | 21.36 | 10.68 – 42.72 (varied 2-fold); 19.224 – 23.496 (varied ±10%) |
| *K*<sub>*temp*1</sub> | Temperature Hill half-maximal constant under constant light condition (cLL) | 24.1 | 21.69 – 26.51 (varied ±10%) |
| *K*<sub>*temp*2</sub> | Temperature Hill half-maximal constant under long day condition (LD) | 21.36 | 19.224 – 23.496 (varied ±10%) |
| *n*<sub>*temp*</sub> | Temperature Hill coefficient | 18.0 | (9, 10, …, 36) |

### Climate Data

Source: World Meteorological Organization Climatological Standard Normals. Hosted at https://www.ncei.noaa.gov/products/wmo-climate-normals. Downloaded for Strasbourg France on June 15 2026. April: Median daily high: 16.3ºC. Median daily low: 5.7ºC.

### Modeling

To model the phosphorylation dynamics of eS6 under environmental light and temperature cycles together with an endogenous circadian clock, we formulated a system of five coupled ordinary differential equations (ODEs). The state vector *x* = (*I*_clock_, *I*_light_, *I*_temp_, es6, es6-P) tracks three signals alongside the unphosphorylated (es6) and phosphorylated (es6-P) protein concentrations.

The reversible phosphorylation of es6 is governed by

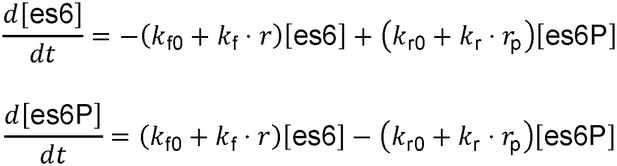

where *k*_f0_ and *k*_f_ denote the baseline and regulated rate constants for forward kinase activity (es6 → es6P) respectively. The latter is scaled by the kinase kinetic multiplier rate (*r*). *k*_r0_ and *k*_r_ denote the baseline and regulated rate constants for reverse phosphatase activity (es6P → es6) respectively. The latter is scaled by the phosphatase kinetic multiplier rate (*r*_p_). Both *r* and *r*_p_ are nonlinear functions of three variables *I*_clock_, *I*_light_, *I*_temp_ representing signal inputs. The structures of the functions (i.e. combinations of signals) were selected via a screening approach. We screened 234 model structures with different modes of signal integration at the kinase and at the phosphatase regulations.

The dynamics of the three signals are modeled as follows. Light and temperature inputs are each modeled as a state variable relaxing toward a time-varying environmental driver with a shared relaxation rate constant *k*_1_:

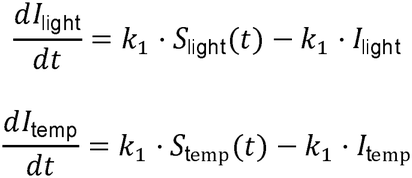

where *S*_light_(*t*) and *S*_temp_(*t*) are piecewise-constant drivers that switch between high and low set-points at defined Zeitgeber transitions each 24-h cycle (ZT0 and ZT16). The specific set-point values, and whether light cycling is present at all, define each simulated experimental condition and case. We assumed that a 24-h sinusoidal wave drives an endogenous clock signal *S*_clock_*(t, T)*, which similarly relaxes into the state variable *I*_clock_:

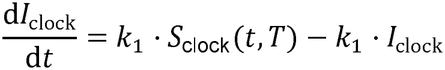

and

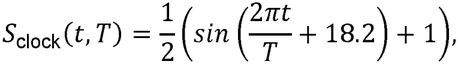

where T = 24 h defines the endogenous circadian period. When the clock input was disengaged (e.g. clock is absent in CCA1-OE) in a simulation, *S*_clock_ was instead held constant at 0.0, removing its rhythmic contribution while preserving a matched baseline level.

Each relaxed signal was used as a variable in a Hill function. *K*_light_ and *K*_temp_ are the threshold constants (the signal intensity at which the Hill function reaches half its maximal value) for light and temperature, respectively, and *n*_light_ and *n*_temp_ are the corresponding Hill coefficients, governing the steepness/cooperativity of each signal’s saturating response:

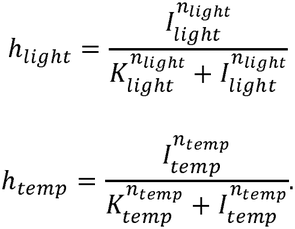

While we kept the signal combination modes flexible in the screening, light was constrained to always be present at the kinase, reflecting the existing data showing the influence of light on kinase. Because light and temperature act in opposite directions on eS6 phosphorylation, temperature was modeled as an inhibitory factor at the kinase. Because temperature and clock act in the same direction, clock was likewise modeled as another inhibitory factor at the kinase:

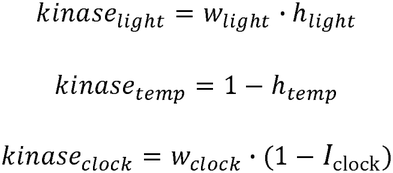

Because the kinase reaction converts es6 to es6-P while the phosphatase reaction converts es6-P back to es6, a signal that produces a coherent, non-contradictory effect on net phosphorylation must act with opposite sign at the two reactions. Accordingly, each signal’s regulatory direction at the phosphatase was set opposite to its direction at the kinase: light, which activates the kinase, was modeled as inhibiting the phosphatase; temperature and clock, which inhibit the kinase, were modeled as activating the phosphatase:

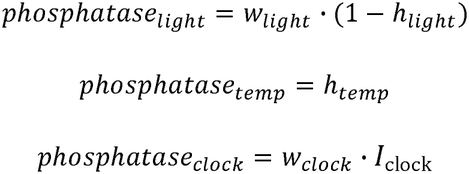

Fitted parameters such as weights and relaxation constants were kept the same between the kinase and phosphatase arms of the model. Throughout our analyses, we assumed that the temperature input and hence the regulatory signal *h*_temp_ described above rises with temperature. However, plants can sense either cold or warm temperature, or both. If cold temperature is sensed, *h*_temp_ should take an additive inverse-like form of temperature input, but the Hill function must then be changed to an inhibitory form to accommodate regulatory direction inferred from the data. Therefore, regardless of the sensing mechanism, *h*_temp_ has the same input-response curve with respect to temperature (low temperature giving low *h*_temp_ value under any form of expression). For this reason, we did not consider cold and warm temperatures separately.

The combinations of these signals can be additive or multiplicative forms of Hill functions. At each of the kinase and phosphatase reactions, the three signal-derived terms were combined using either additive or multiplicative operators to generate candidate regulation functions:

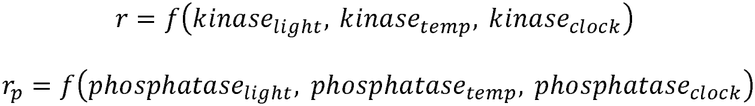

To distinguish model structures with short text, we denote the light-, temperature-, and clock-derived regulatory terms at each reaction as L, W, and C, respectively (i.e. *kinase*_*light*_, *kinase*_*temp*_, *kinase*_*clock*_ at the kinase, and *phosphatase*_*light*_, *phosphatase*_*temp*_, *phosphatase*_*clock*_ at the phosphatase) (The parameter values between kinase and phosphatase regulations can still differ). Candidate forms ranged from single-signal dependence, through pairwise additive (e.g. *L* + *W*) or multiplicative (e.g. *L* · *W*) combinations, to three-way additive (*L* + *W* + *C*), three-way multiplicative (*L* · *W* · *C*), and mixed forms combining an additive pair with a multiplicative third term or vice versa (e.g. (*L* + *W*) · *C*, (*L* · *W*) + *C*). Kinase regulation was constrained to always include a light-dependent term with temperature and clock terms each independently optional. This yielded 13 distinct kinase forms. Phosphatase regulation carried no such constraint, and any combination of the three signals: additive, multiplicative, or mixed, was permitted, yielding 18 distinct phosphatase forms (including a constant one). Combining all kinase and phosphatase forms produced 234 candidate model structures in total.

The parameter values were first sampled randomly from a wide range in the first batch and then constrained to a narrower range based on the first batch of screening (Table 1). In the second batch of screening, parameter values (*k*_1_, *k*_*r*_, *k*_*f*_, *k*_*r*0_, *k*_*f*0_, *w*_*light*_, *w*_*clock*_, *K*_light_, *n*_light_, *K*_temp_, *n*_temp_) were first sampled independently and at random from a log-normal distribution centered on each parameter’s reference value (the best performing set from the first batch) and spanning a ±2-fold range and screened across all 234 candidate structures.

To score each model structure, we first compared its simulated eS6-P dynamics with the experimental data in terms of fold-change (e.g. *FC*_*sim*_ *vs FC*_*exp*_ *respectively*) and phase, across a panel of light, temperature, and clock conditions. For every combination of model structure and parameter set, we solved the ODEs under multiple temperature ranges (e.g. 22/22, 28/8, 22/4, and 16/4 °C), with the clock either present or absent, and under two photoperiods: continuous light (cLL) and a long-day (LD) cycle. The first and the second rounds of model screening were performed against 10 experimental conditions in this work. We then extended the screening to 16 conditions, and we further optimized the models. Finally, we used the top-performing models to make predictions under another temperature regime (8/28 °C).

For each condition, we tracked solutions for three consecutive 24-hour cycles and, within each cycle, found the peak and trough es6P concentration. We calculated a fold-change (FC) and asked whether the peak fell during the subjective day (ZT0–16) or night (ZT16–24). If the fold-change was below 1.5, we treated the cycle as flat when we scored our models, i.e. no real oscillation with no phase information.

We then compared the simulated result to the experimental data for that condition. If the two did not agree on phase (day vs. night peak), the condition obtained no reward score, regardless of fold change. If the phases agree, a reward score:

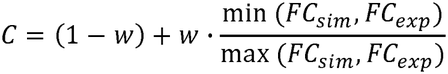

where *w* = 0.5, the minimal reward score without the consideration of fold change. The score can increase toward 1 as the fold-changes (FC) converge. The parameter set’s overall score was the average score across all conditions included in the fitness calculation.

We ranked network structures hierarchically, using their best-performing parameter sets. For each structure, we first computed the average number of experimental conditions met across the top P parameter sets. Ties were broken, in order, by the mean score of the same top P sets, the number of parameter sets that performed well overall, and the single best score.

The number of conditions used in scoring, N, varied across screening rounds depending on which light/temperature regimes (e.g. cLL or LD light conditions, which temperature cycles are included) and clock conditions were included. We ran two rounds of screens using first with 10 experimental conditions in this study. We then included 6 more conditions. A parameter set’s overall score was the average credit across whichever N conditions were scored in that round:

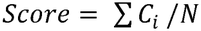

We found that the top performing models with the common regulation combination at the phosphatase have the form

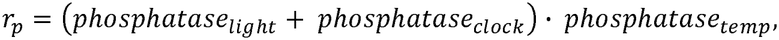

i.e. light- and clock-derived phosphatase activity combining additively, with their joint contribution gated multiplicatively by temperature. The kinase regulation *r* = *f*(*kinase*_*light*_, *kinase*_*temp*_, *kinase*_*clock*_) varied across the top-performing structures.

Based on the results of parameter screening for 16 experimental conditions in the study, the sampling range for the temperature Hill threshold *K*_temp_ was further narrowed to ±10% around its reference value. With the remaining parameters resampled within the original 2-fold range, we performed a third, even more focused screen (**Table 1**).

Code for reproducing simulation results can be found at the GitHub repository https://github.com/SuchanaChakravarty/es6p-circadian

## Author Contributions

MB planned and performed experiments, SC and TH created mathematical models, AGvA supervised experimentation, TH and AGvA designed research, MB, SC, TH and AGvA analyzed data. MB, SC, TH and AGvA wrote the paper.

## Acknowledgments

This work was supported by grants R15 GM129672 from the US National Institutes of Health and IOS-PGRP-2350447 from the National Science Foundation, both to AGV and TH. Additional funding came from NIH R35GM149531 to TH. URLs of funders websites: https://reporter.nih.gov/advanced-search and https://www.nsf.gov/awardsearch/advanced-search. The funders had no role in study design, data collection and analysis, decision to publish, or preparation of the manuscript. AVA and MB thank Erin Bassett and Colin Johannes for assisting with the experiments.

## Supplementary Material

The supplementary material includes five Supplementary Figures S1 to S5.

## Competing Interests

The authors have declared that no competing interests exist.

## Data Availability Statement

All relevant data are within the manuscript and its supporting information files.

## Notes

### Competing Interest Statement

The authors have declared no competing interest.

## References

Anton-Sales C, Severing E, McClung CR, Jeuken M, Bonnema G (2026) Breeding on Time: Plant Chronobiology in the Face of Climate Change. Plant & cell physiology. doi:10.1093/pcp/pcag134

Artins A, Martins MCM, Meyer C, Fernie AR, Caldana C (2024) Sensing and regulation of C and N metabolism - novel features and mechanisms of the TOR and SnRK1 signaling pathways. Plant J 118 (5):1268–1280. doi:10.1111/tpj.16684

Avello PA, Davis SJ, Ronald J, Pitchford JW (2019) Heat the Clock: Entrainment and Compensation in Arabidopsis Circadian Rhythms. J Circadian Rhythms 17:5. doi:10.5334/jcr.179

Blair EJ, Goralogia GS, Lincoln MJ, Imaizumi T, Nagel DH (2022) Clock-Controlled and Cold-Induced CYCLING DOF FACTOR6 Alters Growth and Development in Arabidopsis. Front Plant Sci 13:919676. doi:10.3389/fpls.2022.919676

Bohlen J, Roiuk M, Teleman AA (2021) Phosphorylation of ribosomal protein S6 differentially affects mRNA translation based on ORF length. Nucleic Acids Res 49 (22):13062–13074. doi:10.1093/nar/gkab1157

Boix M, Garcia-Rodriguez A, Castillo L, Miro B, Hamilton F, Tolak S, Perez A, Monte-Bello C, Caldana C, Henriques R (2024) 40S Ribosomal protein S6 kinase integrates daylength perception and growth regulation in Arabidopsis thaliana. Plant Physiol 195 (4):3039–3052. doi:10.1093/plphys/kiae254

Bonnot T, Blair EJ, Cordingley SJ, Nagel DH (2021) Circadian coordination of cellular processes and abiotic stress responses. Curr Opin Plant Biol 64:102133. doi:10.1016/j.pbi.2021.102133

Bonnot T, Somayanda I, Jagadish SVK, Nagel DH (2023) Time of day and genotype sensitivity adjust molecular responses to temperature stress in sorghum. Plant J 116 (4):1081–1096. doi:10.1111/tpj.16467

Busche M, Scarpin MR, Hnasko R, Brunkard JO (2021) TOR coordinates nucleotide availability with ribosome biogenesis in plants. Plant Cell 33 (5):1615–1632. doi:10.1093/plcell/koab043

Cao R (2018) mTOR Signaling, Translational Control, and the Circadian Clock. Front Genet 9:367. doi:10.3389/fgene.2018.00367

Chen GH, Liu MJ, Xiong Y, Sheen J, Wu SH (2018) TOR and RPS6 transmit light signals to enhance protein translation in deetiolating Arabidopsis seedlings. Proc Natl Acad Sci U S A 115 (50):12823–12828. doi:10.1073/pnas.1809526115

Cho Y, Chen GH, Wu SH (2026) Fully Tunable Phosphorylation of RPS6A Ensures the Successful Development of Arabidopsis Seedlings. Plant Cell Environ 49 (5):2783–2794. doi:10.1111/pce.70426

Choudhary MK, Nomura Y, Wang L, Nakagami H, Somers DE (2015) Quantitative Circadian Phosphoproteomic Analysis of Arabidopsis Reveals Extensive Clock Control of Key Components in Physiological, Metabolic, and Signaling Pathways. Mol Cell Proteomics 14 (8):2243–2260. doi:10.1074/mcp.M114.047183

Chung BYW, Balcerowicz M, Di Antonio M, Jaeger KE, Geng F, Franaszek K, Marriott P, Brierley I, Firth AE, Wigge PA (2020) An RNA thermoswitch regulates daytime growth in Arabidopsis. Nat Plants 6 (5):522–532. doi:10.1038/s41477-020-0633-3

Dasgupta A, Urquidi Camacho RA, Enganti R, Cho SK, Tucker LL, Torreverde JS, Abraham PE, von Arnim AG (2024) A phosphorylation-deficient ribosomal protein eS6 is largely functional in Arabidopsis thaliana, rescuing mutant defects from global translation and gene expression to photosynthesis and growth. Plant Direct 8 (1):e566. doi:10.1002/pld3.566

Dobrenel T, Mancera-Martinez E, Forzani C, Azzopardi M, Davanture M, Moreau M, Schepetilnikov M, Chicher J, Langella O, Zivy M, Robaglia C, Ryabova LA, Hanson J, Meyer C (2016) The Arabidopsis TOR Kinase Specifically Regulates the Expression of Nuclear Genes Coding for Plastidic Ribosomal Proteins and the Phosphorylation of the Cytosolic Ribosomal Protein S6. Front Plant Sci 7:1611. doi:10.3389/fpls.2016.01611

Edwards KD, Lynn JR, Gyula P, Nagy F, Millar AJ (2005) Natural allelic variation in the temperature-compensation mechanisms of the Arabidopsis thaliana circadian clock. Genetics 170 (1):387–400. doi:10.1534/genetics.104.035238

Enganti R, Cho SK, Toperzer JD, Urquidi-Camacho RA, Cakir OS, Ray AP, Abraham PE, Hettich RL, von Arnim AG (2018) Phosphorylation of Ribosomal Protein RPS6 Integrates Light Signals and Circadian Clock Signals. Front Plant Sci 8:2210. doi:10.3389/fpls.2017.02210

Gould PD, Locke JC, Larue C, Southern MM, Davis SJ, Hanano S, Moyle R, Milich R, Putterill J, Millar AJ, Hall A (2006) The molecular basis of temperature compensation in the Arabidopsis circadian clock. Plant Cell 18 (5):1177–1187. doi:10.1105/tpc.105.039990

Gould PD, Ugarte N, Domijan M, Costa M, Foreman J, Macgregor D, Rose K, Griffiths J, Millar AJ, Finkenstadt B, Penfield S, Rand DA, Halliday KJ, Hall AJ (2013) Network balance via CRY signalling controls the Arabidopsis circadian clock over ambient temperatures. Mol Syst Biol 9:650. doi:10.1038/msb.2013.7

Greenham K, Sartor RC, Zorich S, Lou P, Mockler TC, McClung CR (2020) Expansion of the circadian transcriptome in Brassica rapa and genome-wide diversification of paralog expression patterns. Elife 9. doi:10.7554/eLife.58993

Grinevich DO, Desai JS, Stroup KP, Duan J, Slabaugh E, Doherty CJ (2019) Novel transcriptional responses to heat revealed by turning up the heat at night. Plant Mol Biol 101 (1-2):1–19. doi:10.1007/s11103-019-00873-3

Johansson H, Jones HJ, Foreman J, Hemsted JR, Stewart K, Grima R, Halliday KJ (2014) Arabidopsis cell expansion is controlled by a photothermal switch. Nat Commun 5:4848. doi:10.1038/ncomms5848

Khapre RV, Kondratova AA, Patel S, Dubrovsky Y, Wrobel M, Antoch MP, Kondratov RV (2014) BMAL1-dependent regulation of the mTOR signaling pathway delays aging. Aging (Albany NY) 6 (1):48–57. doi:10.18632/aging.100633

Krahmer J, Hindle M, Perby LK, Mogensen HK, Nielsen TH, Halliday KJ, van Ooijen G, Le Bihan T, Millar AJ (2022) The Circadian Clock Gene Circuit Controls Protein and Phosphoprotein Rhythms in Arabidopsis thaliana. Mol Cell Proteomics 21 (1):100172. doi:10.1016/j.mcpro.2021.100172

Lakin-Thomas P (2023) The Case for the Target of Rapamycin Pathway as a Candidate Circadian Oscillator. Int J Mol Sci 24 (17). doi:10.3390/ijms241713307

Li X, Ma D, Lu SX, Hu X, Huang R, Liang T, Xu T, Tobin EM, Liu H (2016) Blue Light- and Low Temperature-Regulated COR27 and COR28 Play Roles in the Arabidopsis Circadian Clock. Plant Cell 28 (11):2755–2769. doi:10.1105/tpc.16.00354

Liu Y, Hu J, Duan X, Ding W, Xu M, Xiong Y (2025) Target of Rapamycin (TOR): A Master Regulator in Plant Growth, Development, and Stress Responses. Annu Rev Plant Biol 76 (1):341–371. doi:10.1146/annurev-arplant-083123-050311

Lu SX, Knowles SM, Andronis C, Ong MS, Tobin EM (2009) CIRCADIAN CLOCK ASSOCIATED1 and LATE ELONGATED HYPOCOTYL function synergistically in the circadian clock of Arabidopsis. Plant Physiol 150 (2):834–843. doi:10.1104/pp.108.133272

Maeda AE, Nakamichi N (2025) Temperature compensation of the Arabidopsis circadian clock. NPJ Biol Timing Sleep 2 (1). doi:10.1038/s44323-025-00058-w

Mancera-Martinez E, Dong Y, Makarian J, Srour O, Thiebeauld O, Jamsheer M, Chicher J, Hammann P, Schepetilnikov M, Ryabova LA (2021) Phosphorylation of a reinitiation supporting protein, RISP, determines its function in translation reinitiation. Nucleic Acids Res 49 (12):6908–6924. doi:10.1093/nar/gkab501

Matsushika A, Makino S, Kojima M, Yamashino T, Mizuno T (2002) The APRR1/TOC1 quintet implicated in circadian rhythms of Arabidopsis thaliana: II. Characterization with CCA1-overexpressing plants. Plant & cell physiology 43 (1):118–122

Meyuhas O (2015) Ribosomal Protein S6 Phosphorylation: Four Decades of Research. International review of cell and molecular biology 320:41–73. doi:10.1016/bs.ircmb.2015.07.006

Michael TP, Salome PA, McClung CR (2003) Two Arabidopsis circadian oscillators can be distinguished by differential temperature sensitivity. Proc Natl Acad Sci U S A 100 (11):6878–6883. doi:10.1073/pnas.1131995100

Missra A, Ernest B, Lohoff T, Jia Q, Satterlee J, Ke K, von Arnim AG (2015) The Circadian Clock Modulates Global Daily Cycles of mRNA Ribosome Loading. Plant Cell 27 (9):2582–2599. doi:10.1105/tpc.15.00546

Mizoguchi T, Wheatley K, Hanzawa Y, Wright L, Mizoguchi M, Song HR, Carre IA, Coupland G (2002) LHY and CCA1 are partially redundant genes required to maintain circadian rhythms in Arabidopsis. Dev Cell 2 (5):629–641. doi:10.1016/s1534-5807(02)00170-3

Nieto C, Catalan P, Luengo LM, Legris M, Lopez-Salmeron V, Daviere JM, Casal JJ, Ares S, Prat S (2022) COP1 dynamics integrate conflicting seasonal light and thermal cues in the control of Arabidopsis elongation. Sci Adv 8 (33):eabp8412. doi:10.1126/sciadv.abp8412

Nishio H, Cano-Ramirez DL, Muranaka T, de Barros Dantas LL, Honjo MN, Sugisaka J, Kudoh H, Dodd AN (2024) Circadian and environmental signal integration in a natural population of Arabidopsis. Proc Natl Acad Sci U S A 121 (35):e2402697121. doi:10.1073/pnas.2402697121

Ohara T, Fukuda H, Tokuda IT (2015) Phase response of the Arabidopsis thaliana circadian clock to light pulses of different wavelengths. J Biol Rhythms 30 (2):95–103. doi:10.1177/0748730415576426

Oravec MW, Greenham K (2022) The adaptive nature of the plant circadian clock in natural environments. Plant Physiol 190 (2):968–980. doi:10.1093/plphys/kiac337

Panchy N, von Arnim AG, Hong T (2020) Early Detection of Daylengths with a Feedforward Circuit Coregulated by Circadian and Diurnal Cycles. Biophys J 119 (9):1878–1895. doi:10.1016/j.bpj.2020.09.025

Pfeiffer A, Janocha D, Dong Y, Medzihradszky A, Schone S, Daum G, Suzaki T, Forner J, Langenecker T, Rempel E, Schmid M, Wirtz M, Hell R, Lohmann JU (2016) Integration of light and metabolic signals for stem cell activation at the shoot apical meristem. Elife 5. doi:10.7554/eLife.17023

Ramanathan C, Kathale ND, Liu D, Lee C, Freeman DA, Hogenesch JB, Cao R, Liu AC (2018) mTOR signaling regulates central and peripheral circadian clock function. PLoS Genet 14 (5):e1007369. doi:10.1371/journal.pgen.1007369

Ring NAR, Dworak H, Bachmann B, Schadl B, Valdivieso K, Rozmaric T, Heimel P, Fischer I, Klinaki E, Gutasi A, Schuetzenberger K, Leinfellner G, Ferguson J, Drechsler S, Mildner M, Schosserer M, Slezak P, Meyuhas O, Gruber F, Grillari J, Redl H, Ogrodnik M (2023) The p-rpS6-zone delineates wounding responses and the healing process. Dev Cell 58 (11):981–992 e986. doi:10.1016/j.devcel.2023.04.001

Salome PA, McClung CR (2005) PSEUDO-RESPONSE REGULATOR 7 and 9 are partially redundant genes essential for the temperature responsiveness of the Arabidopsis circadian clock. Plant Cell 17 (3):791–803. doi:10.1105/tpc.104.029504

Salome PA, Weigel D, McClung CR (2010) The role of the Arabidopsis morning loop components CCA1, LHY, PRR7, and PRR9 in temperature compensation. Plant Cell 22 (11):3650–3661. doi:10.1105/tpc.110.079087

Thines B, Harmon FG (2010) Ambient temperature response establishes ELF3 as a required component of the core Arabidopsis circadian clock. Proc Natl Acad Sci U S A 107 (7):3257–3262. doi:10.1073/pnas.0911006107

Turck F, Kozma SC, Thomas G, Nagy F (1998) A heat-sensitive Arabidopsis thaliana kinase substitutes for human p70s6k function in vivo. Mol Cell Biol 18 (4):2038–2044

Turck F, Zilbermann F, Kozma SC, Thomas G, Nagy F (2004) Phytohormones participate in an S6 kinase signal transduction pathway in Arabidopsis. Plant Physiol 134 (4):1527–1535. doi:10.1104/pp.103.035873

Wang S, Steed G, Webb AAR (2022) Circadian entrainment in Arabidopsis. Plant Physiol 190 (2):981–993. doi:10.1093/plphys/kiac204

Wang ZY, Tobin EM (1998) Constitutive expression of the CIRCADIAN CLOCK ASSOCIATED 1 (CCA1) gene disrupts circadian rhythms and suppresses its own expression. Cell 93 (7):1207–1217

Williams AJ, Werner-Fraczek J, Chang IF, Bailey-Serres J (2003) Regulated phosphorylation of 40S ribosomal protein S6 in root tips of maize. Plant Physiol 132 (4):2086–2097

Wu R, Dang F, Li P, Wang P, Xu Q, Liu Z, Li Y, Wu Y, Chen Y, Liu Y (2019) The Circadian Protein Period2 Suppresses mTORC1 Activity via Recruiting Tsc1 to mTORC1 Complex. Cell Metab 29 (3):653–667 e656. doi:10.1016/j.cmet.2018.11.006

Yerlikaya S, Meusburger M, Kumari R, Huber A, Anrather D, Costanzo M, Boone C, Ammerer G, Baranov PV, Loewith R (2016) TORC1 and TORC2 work together to regulate ribosomal protein S6 phosphorylation in Saccharomyces cerevisiae. Molecular biology of the cell 27 (2):397–409. doi:10.1091/mbc.E15-08-0594

Zielinski T, Hay J, Millar AJ (2022) Period Estimation and Rhythm Detection in Timeseries Data Using BioDare2, the Free, Online, Community Resource. Methods Mol Biol 2398:15–32. doi:10.1007/978-1-0716-1912-4_2

Zielinski T, Moore AM, Troup E, Halliday KJ, Millar AJ (2014) Strengths and limitations of period estimation methods for circadian data. PLoS One 9 (5):e96462. doi:10.1371/journal.pone.0096462

