## Supplemental Figures 1-5 for "A three-way logic gate on the ribosome processes light, temperature and clock signals"

Supplemental Figure S1

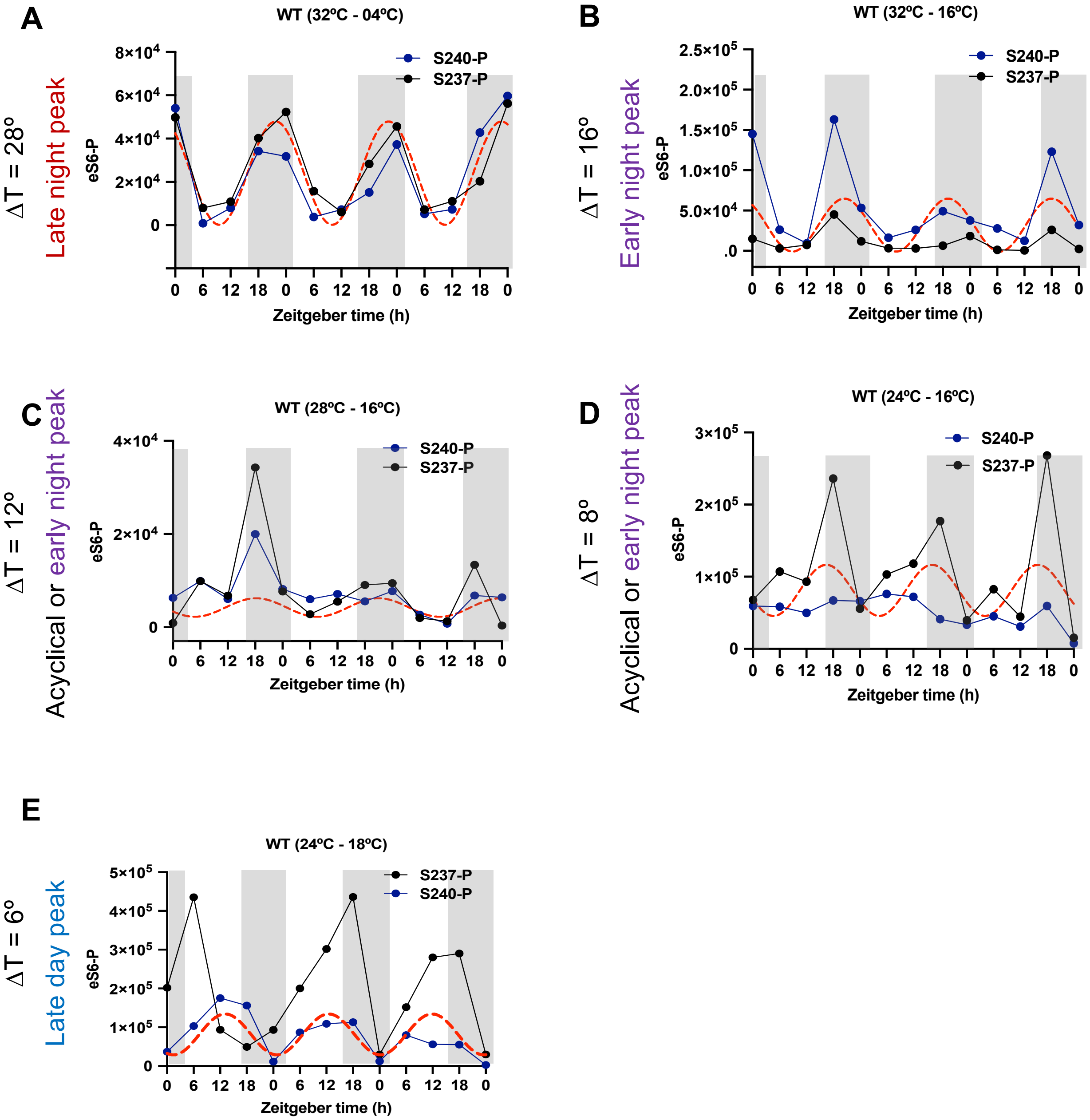


**Supplemental Figure S1. Intermediate temperature differentials perturb rhythmicity in eS6-P.** Wild-type seedlings were germinated at 22ºC and entrained under long-day (LD). They were switched to the indicated temperature cycle (day=warm) and sampled for three days. **(A-E)** Single experiments are plotted without median-centering. eS6-P units are on an arbitrary scale. As the temperature differential shrinks, the peak in eS6-P gradually shifts towards earlier time points. For details see legend to Fig. 2.

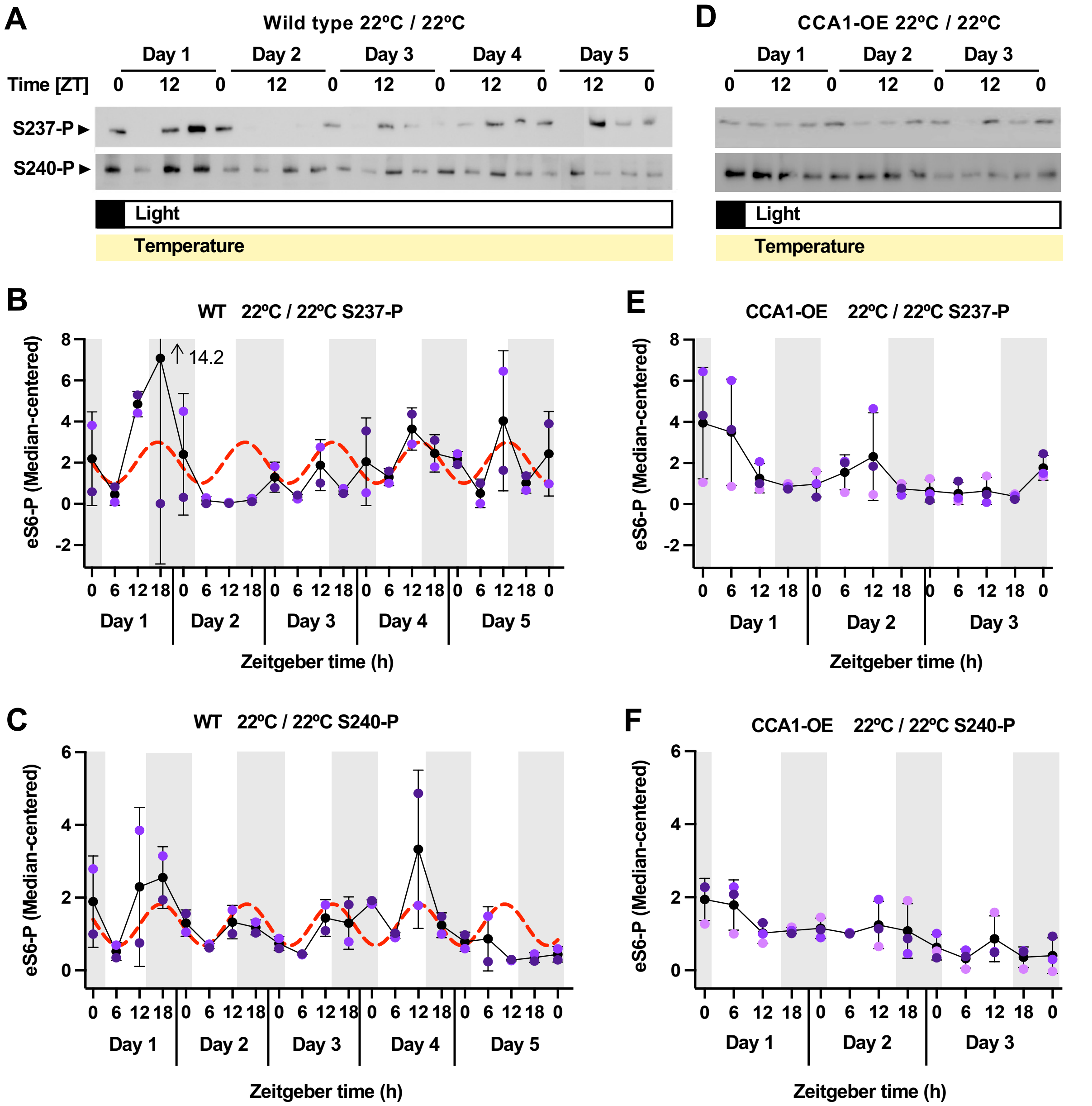


**Supplemental Figure S2. eS6-P cycles with a weak clock-driven night-peak under continuous light and constant temperature.** Wild-type (WT) and CCA1 overexpression (CCA1-OE) seedlings were germinated at 22ºC and entrained under long-day (LD) conditions. They were then transferred to continuous light at constant temperature (22°C/22°C) and sampled every 6 h over 3-5 days. **(A, D)** Representative immunoblots showing eS6 phosphorylation at S237-P and S240-P in WT and CCA1-OE seedlings. The bars below the blots indicate prior light–dark conditions and constant temperature during sampling. **(B, C, E, F)** Quantification of S237-P and S240-P in WT and CCA1-OE seedlings. Signals were median-centered and plotted with averages and standard deviation from two or three biological replicates. Grey shading indicates subjective night based on prior LD entrainment. In B and C, the stippled red line is a hand-fitted cosine function. In a separate, replicated experiment in wild type, eS6-P was even more erratic, with the lowest values generally around ZT12 and higher values in the night.

Supplemental Figure S3

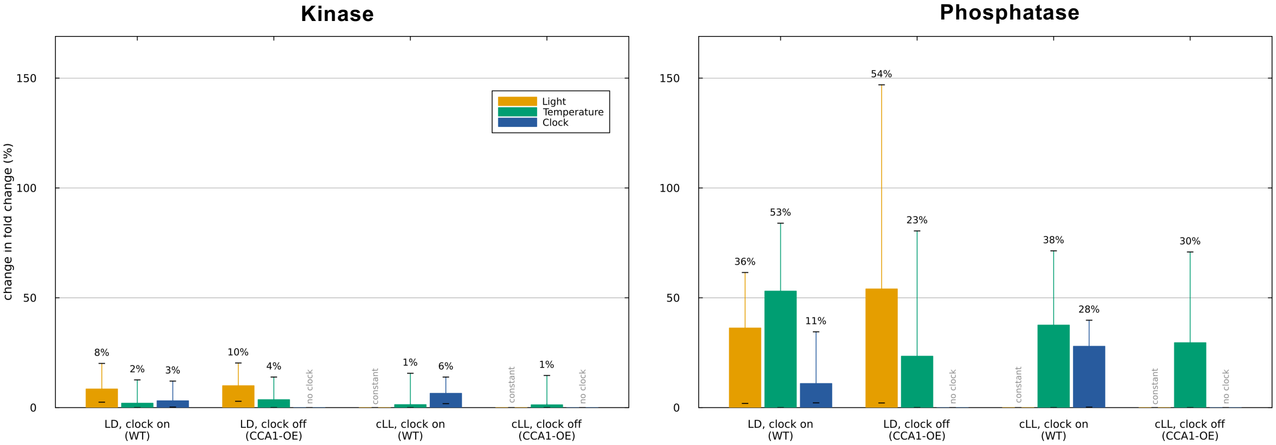


**Supplemental Figure S3. Dephosphorylation (phosphatase) is more sensitive to the influences of light, clock, and temperature than phosphorylation (kinase).** The two bar graphs show the median effect size when an individual input is removed. The metric is the fold-change in eS6-P, measured across all models, parameter sets, and temperature cycles. Whiskers show 10th and 90th percentiles.

### Supplemental Figure S4

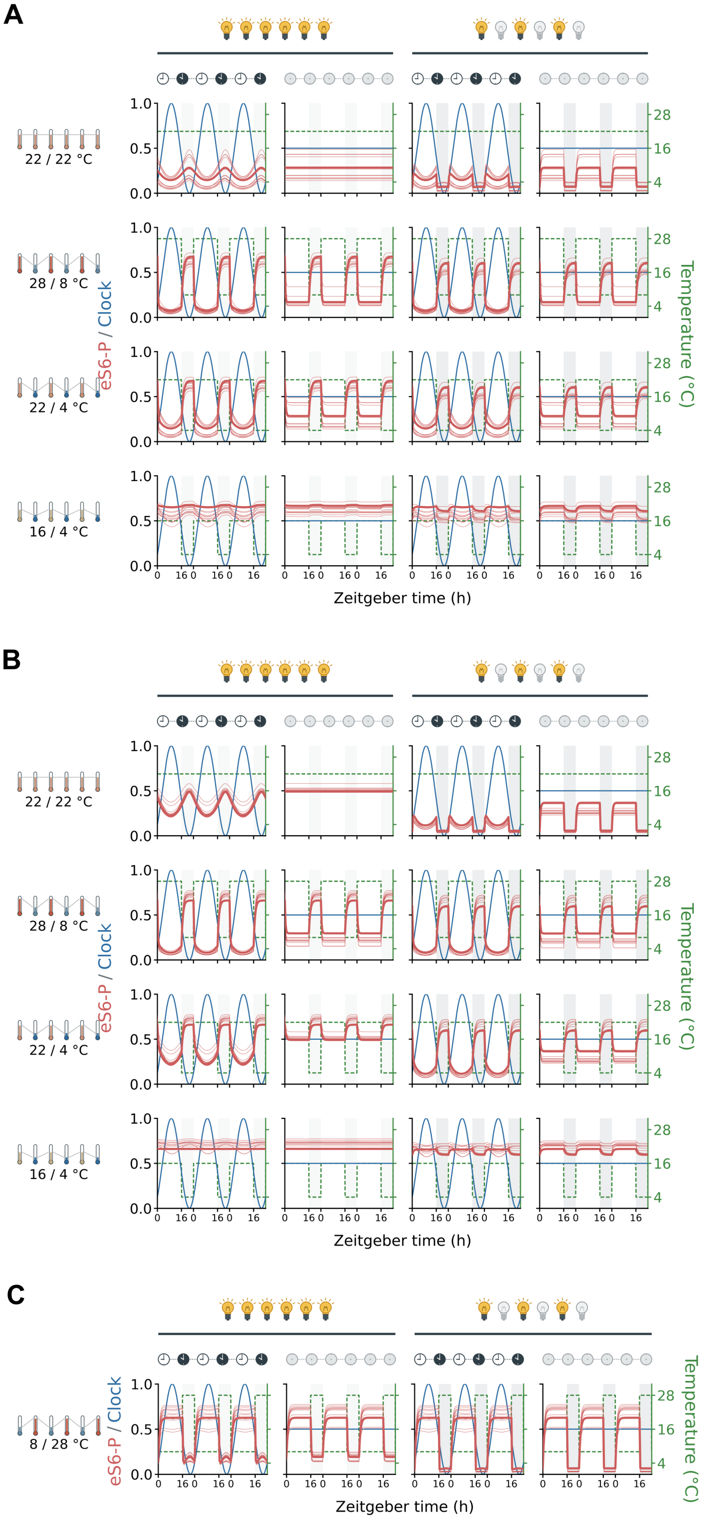


**Supplemental Figure S4. Trajectories of top 13 models under 16 conditions.** A parameter set was randomly chosen from each of the 13 top performing models from the screen. Simulation results under 16 temperature cycle and clock conditions are shown. Thick curves show Model #26 (kinase is regulated by light only). **(A)** Results from an initial screen with wide parameter ranges and a fixed temperature threshold $K_{temp}$ between two light conditions. **(B, C)** Results from the second screen with more focused parameter ranges and variable temperature threshold $K_{temp}$ between two light conditions. **(C)** Results for the inverse temperature cycle, 8ºC day and 28ºC night.

### Supplemental Figure S5

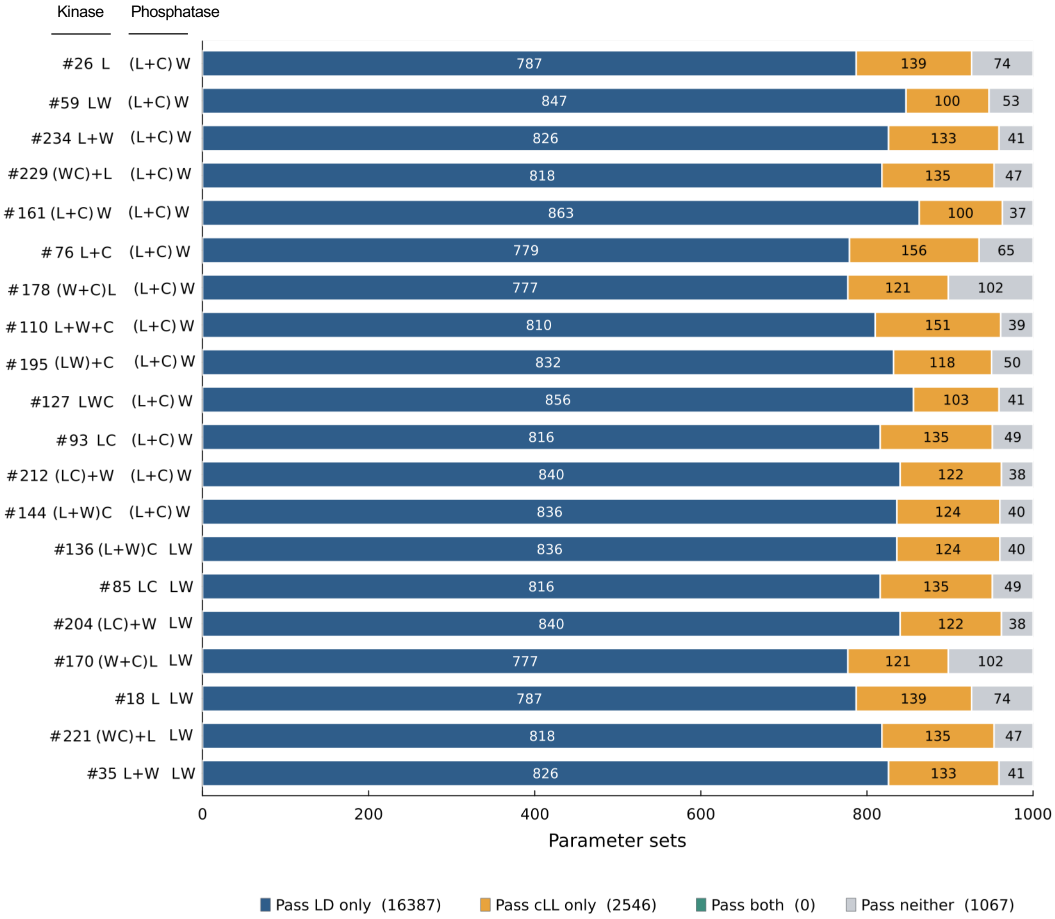



**Supplemental Figure S5. Fitness of the single $K_{temp}$ models for LD and cLL conditions.** When the top 20 network topologies were used to fit the data from both light-dark cycle and continuous light conditions, none of the tested parameter sets could fit both (pass both = 0). Bar lengths and numbers indicate numbers of parameter sets that produced the fitting outcomes. L=light, C=clock, W=warm temperature.
